# Widespread interspecies parasitism during bacterial death and long-term stationary phase

**DOI:** 10.64898/2026.12.08.771479

**Authors:** Shreyansh Umale, Akshit Goyal, Blox Bloxham, Jeff Gore

**Affiliations:** Physics of Living Systems, Massachusetts Institute of Technology, Cambridge, MA, USA.; Microbiology Graduate Program, Massachusetts Institute of Technology, Cambridge, MA, USA.; International Centre for Theoretical Sciences, Tata Institute of Fundamental Research, Bengaluru, India.; Harvard Medical School, Boston, MA, USA.

## Abstract

Microbial communities in natural environments frequently experience prolonged starvation and death. The death phase of *E. coli* was characterized recently, revealing that death rates emerge from a balance between cellular maintenance demands and the recycling of necromass (dead biomass). This raises the question of whether necromass, released as a public good into the shared environment, could mediate ecological interactions between species. Here, using controlled laboratory experiments, we show that interspecies parasitism is the prevalent ecological interaction during bacterial death and the long-term stationary phase. We first characterized death-phase dynamics following starvation for *Citrobacter amalonaticus* (Ca) and *Serratia marcescens* (Sm) and found that Ca parasitizes Sm: Ca disproportionately benefits from the shared necromass pool, at the cost of increasing its competitor Sm’s death rate. To explain this, we developed a mathematical model in which cell death releases resources into a shared pool that transiently sustains viable cells, with species interacting through competition for this pool. This model predicted parasitism to be the most prevalent co-culture interaction — specifically, the slower dier parasitizing the faster dier — which held for the Ca–Sm pair and four out of five co-culture pairs we tested. To capture the transition to the long-term stationary phase, where population density stabilizes after exiting the death phase, we extended the model to include the slow release of nutrients from dead cells. Surprisingly, in co-culture, this model predicted that slowly released nutrients, accumulating over time, could eventually flip the identity of the parasitic species — which we confirmed experimentally by tracking five co-cultures over a month. Our results provide direct evidence of ecological interactions during the death phase and highlight their strong timescale dependence, establishing a quantitative framework for microbial community ecology during starvation.

## Introduction

Microbes are the most abundant organisms on Earth [1], and their remarkable metabolic diversity makes them indispensable drivers of the biogeochemical cycles that sustain life [2]. In natural environments, nutrients are often available as transient patches in soil and marine ecosystems [3, 4], and as a result, microbes experience cycles of feast and famine—periods of growth followed by starvation and death [5–7]. The batch culture growth cycle observed in the laboratory mimics this feast-and-famine cycle, progressing through lag, exponential growth, stationary phase, death phase, and eventually a long-term stationary phase (LTSP) [8].

Since the pioneering work of Monod [9], the exponential growth phase has been studied in extraordinary detail, yielding growth laws [10–13], principles of proteome allocation [14–17], and quantitative trade-offs between growth and lag [18]. A key reason for this progress is that exponential growth is a well-defined steady state whose average properties do not change [19]. By contrast, the death phase was long assumed to lack such regularity and remained poorly characterized [20–24]. Recent work has changed this picture. Schink and colleagues showed that the death rate of *E. coli* under carbon starvation is constant and emerges as a collective property of the culture, set by the balance between maintenance energy demands and nutrient recycling from dead cells [25, 26]. This established exponential death as a well-defined physiological state, analogous to balanced exponential growth.

The insight that dead cells serve as a nutrient source for surviving cells [25] has immediate ecological implications: in a community of multiple species, dead cells represent a shared resource pool that could mediate interspecies interactions. Yet, ecological interactions between microbial species have thus far been studied exclusively during the growth phase [27–36]. To our knowledge, the ecology of the death phase has not been studied, despite the fact that natural microbial communities could spend much of their time starving. Specifically, whether ecological interactions occur during the death phase and whether they follow predictable rules remain unknown.

Further, at even longer timescales, starving cultures enter the LTSP, in which the population stabilizes at low density and can persist for months to years [8]. This phase is thought to be marked by the emergence of the growth advantage in stationary phase (GASP) phenotype, in which mutants with enhanced ability to scavenge limiting nutrients arise and sweep through the population [37–42]. While the GASP phenotype has been extensively characterized in clonal populations, the transition from death phase to LTSP remains poorly understood, and nearly all prior work has been conducted in single-species cultures [43, 44] with only an isolated exception in mixed enterobacterial cultures [45] that looks at intraspecific competition between antibiotic-resistant mutants. How ecological interactions between species unfold during this transition remains entirely unexplored. Here, we ask whether interspecies interactions occur during the death phase and long-term stationary phase (LTSP), and if so, whether a simple quantitative framework can explain and predict them.

## Results

### Direct observation of interspecies parasitism under death phase following carbon starvation

To study the possibility of ecological interactions during the death phase, we tracked the viability of cells following carbon starvation in both monoculture and co-culture (Fig. 1A–B). Following starvation due to exhaustion of the sole carbon source glycerol, we measured viability by counting colonies following daily plating over a week (see Methods for details). We measured the death rate of each species as the rate of decrease in cell viability. A change in the the death rates of species in co-culture compared with monoculture would be a signature of an ecological interaction. If a species dies slower in co-culture, it benefits from the ecological interaction, and if it dies faster, it suffers due to the interaction. We started with the species *Serratia marcescens* (*Sm1*) and *Citrobacter amalonaticus* (*Ca*), which produce red and pale yellow colonies respectively, allowing us to visually distinguish them during plating.

**Figure 1:**
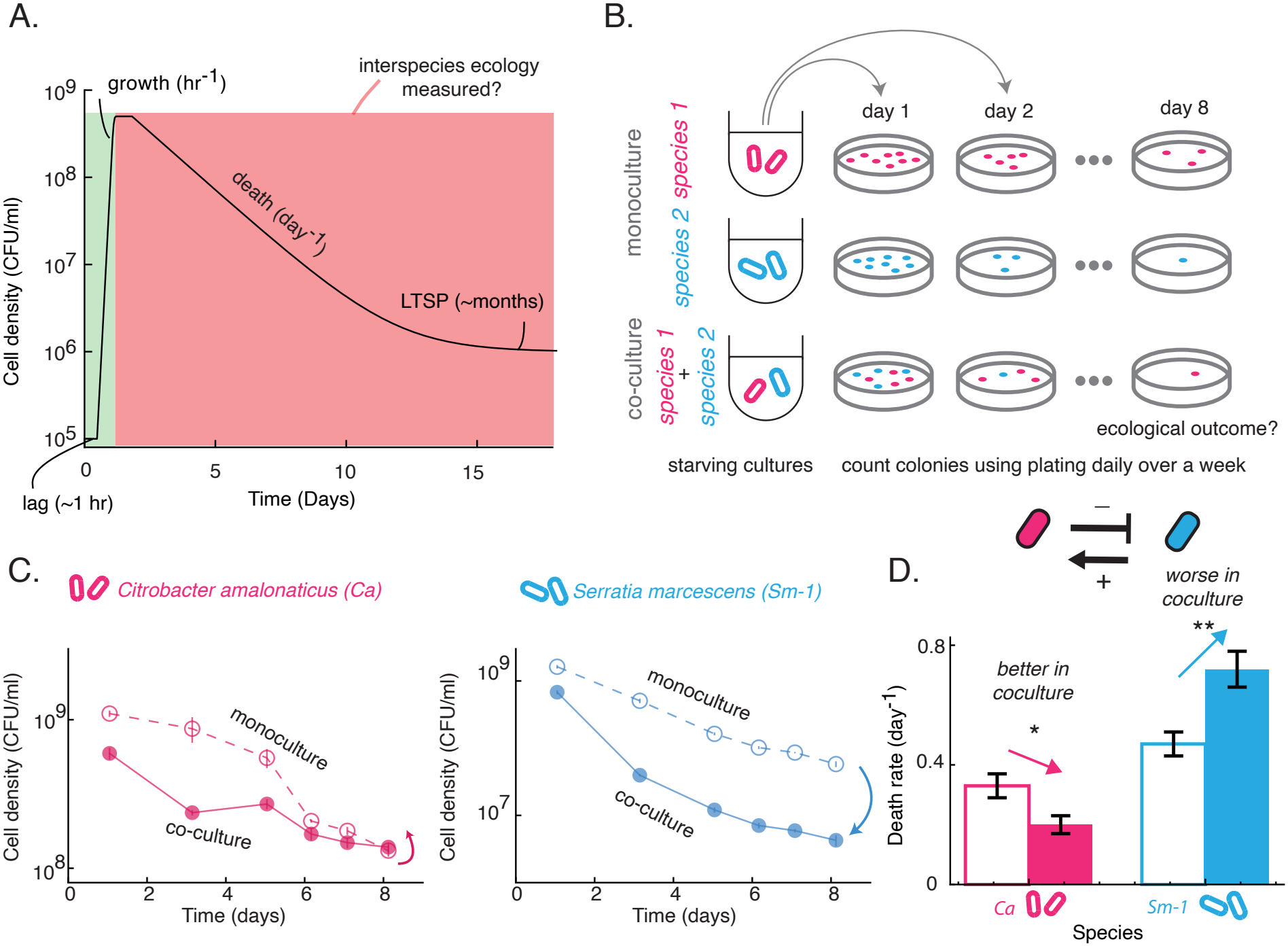
*Citrobacter amalonaticus* (Ca) parasitizes on *Serratia marcescencs* (Sm1) during their co-culture death phase. **A** Schematic of a typical microbial life-cycle annotated with distinct life-history phases with their characteristic timescales in parentheses: lag, exponential growth, stationary, death, and long-term stationary phase. **B** Scheme of a death experiment of the *Ca-Sm1* species pair to test for ecological interactions by comparing death dynamics in monoculture and co-culture. Wherein *Ca* and *Sm1* are both individually grown on glycerol and together in co-culture until they exhaust the carbon source and die due to starvation. The dynamics of the death phase are tracked using plating and colony counting. **C** Death curves obtained by following the scheme described in **B**, show that *Ca*(red) and *Sm1* (blue) die exponentially in monoculture under C-starvation. Shown are mean cell densities for *N* =3 replicates for both species. **B** Following the co-culture scheme from **B**, in the co-culture of *Ca* and *Sm1*, the death rate of *Sm1* is increased from 0.47 *±* 0.02 to 0.7 *±* 0.07 per day, while the death rate of *Ca* is reduced from 0.33 *±* 0.04 to 0.18 *±* 0.02 per day. **D** To understand the nature and direction of the ecological interaction clearly, we plot the mean death rate comparison for both species across *N* =3 replicates in co-culture versus monoculture.

In monoculture, both species showed exponential death dynamics post starvation, with *Ca* dying more slowly (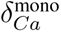 = 0.33 day*^−^*^1^) than *Sm1* (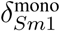 = 0.47 day*^−^*^1^). Surprisingly, in co-culture, the death rates of both species differed significantly from their monocultures: *Ca* died more slowly than its monoculture (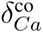 = 0.24 day*^−^*^1^) while *Sm1* died faster (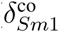 = 0.73 day*^−^*^1^) (Fig. 1C–D). As a result, over time, the co-culture shifted increasingly in favor of *Ca* (Fig. 1D). As a result, over time, the relative population density in the co-culture shifted increasingly in favor of *Ca*. During the death phase, we therefore observe a striking parasitic interaction in which *Ca* benefits at the direct expense of *Sm1*. To our knowledge, this is the first direct observation of ecological interactions during the death phase.

### Simple consumer-resource model captures death dynamics and predicts that slow-dying-slower parasitism should be prevalent

To understand why parasitism emerged during the death phase, we developed a minimal consumer-resource model. Our model generalizes previous work on modeling single-species exponential death in which a species’ death rate reflects a steady-state balance between nutrients released by dead cells and maintenance demands of viable cells [25]. In contrast with this previous work—which focused solely on the steady-state death rate—our model explicitly follows both population and resource dynamics during the death phase, including the establishment of the steady-state.

To do this, we assume that upon death, dead cells release nutrients into a resource pool *R* (Fig. 2A). Viable cells take up this resource at a rate *r* with yield *Y*, but must meet their maintenance demand *β* to remain viable (see Methods for model equations and details). Specifically, we assume that a species’ net per capita growth rate is *γ*(*R*) = *rY R− β*. Here, *γ >* 0 indicates growth, while *γ <* 0 indicates death. Net growth is only possible above a minimum resource concentration *R^†^* = *β/rY*; below this threshold, uptake cannot cover maintenance and cells die.

**Figure 2:**
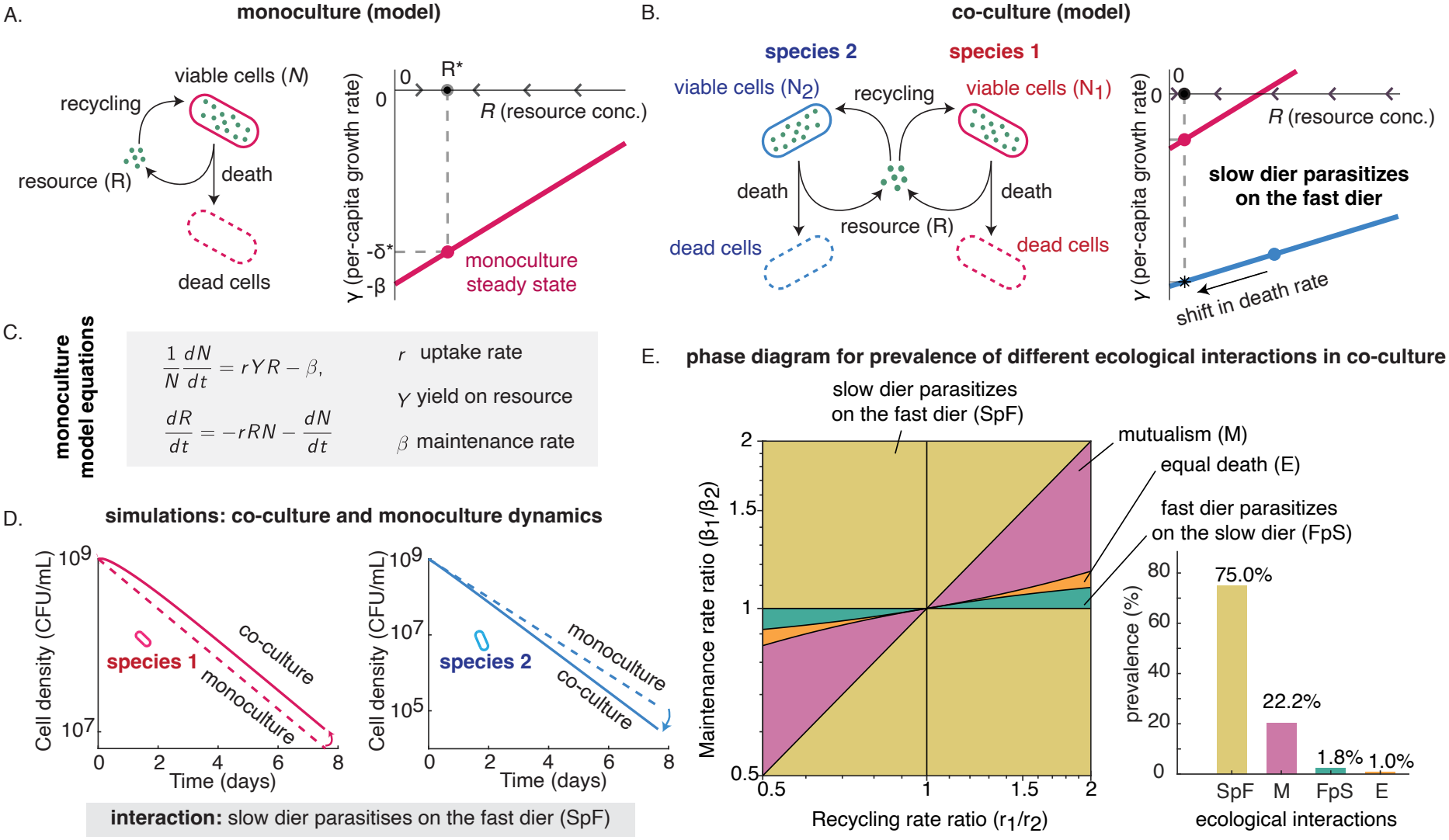
A consumer-resource model predicts parasitism by the slower-dying strain as the dominant co-culture death-phase interaction. **A**. Schematic of consumer resource model based on necromass recycling for a single species, in which viable cells in a batch culture die and replenish the pool of dead cells that are immediately converted to nutrients (resource R). This model reproduces the exponential death phase at a death rate *δ^∗^* that emerges from a balance between maintenance and recycling. **B**. Schematic for the consumer-resource model for a two-species co-culture. Based solely on the configuration of the species’ specific growth rate vs. resource concentration plots, different steady-state outcomes can be inferred. The black arrow indicates a shift for species 2 to a new fixed point in co-culture. **C**. Mathematical equations for the consumer-resource model for a single species. **D**. An example comparison of the population dynamics in monoculture vs. co-culture for each species within the modeling framework. **E**. A phase diagram of possible co-culture outcomes for this model can be created by exploring all possible configurations for the lines in *γ* vs. R plots. Plot on the right summarizes the prevalence of each ecological outcome by computing the corresponding regional area in the phase diagram.

This is consistent with experimental observations of a finite minimum substrate concentration for growth [46–49]. For simplicity, we assume that *γ* increases linearly with *R*, as expected in the low concentration regime of Monod growth relevant to starving populations [9]. We also assume that dying cells rapidly release resources into a shared pool *R*, e.g., via lysis.

For a single species, the model recapitulates exponential death at a steady-state rate *δ^∗^* = *β/*(1 + *Y*), set by the balance between maintenance demand *β* and yield *Y* [25, 26] (Fig. 2C). Graphically, each species has a characteristic resource concentration *R^∗^* and death rate *δ^∗^* at steady-state when growing in monoculture (Fig. 2A). This steady-state is also stable: if *R* drops below *R^∗^*, cells die faster, releasing nutrients that restore *R*; if *R* rises above *R^∗^*, cells consume the surplus. Slower diers either have a lower maintenance cost *β* or a higher yield *Y*.

In the model, it is competition for the shared resource *R* that mediates ecological interactions between species in the death phase. Because the slower dier also consumes resource *R* faster (Methods), it depletes the shared resource pool close to its monoculture concentration (Fig. 2B). The faster dier dies even faster than its monoculture death rate due to a lower co-culture resource concentration. The slower dier thus benefits from the extra nutrients released by its partner’s faster death, and as a result, dies slower than its monoculture. This results in parasitism (Fig. 2D). Thus the model provides a simple explanation for the surprising parasitic interaction we observed between *Ca* and *Sm1* (Fig. 1E), grounded in necromass-recycling.

To test if this ecological outcome is generic, we simulated pairwise co-cultures for a variety of possible maintenance curves *γ*(*R*) and constructed a phase diagram of co-culture outcomes (Fig. 2E). This diagram revealed four possible interactions: two forms of parasitism (slow parasitizing on fast-dier (SpF) and fast parasitizing on the slow-dier (FpS)), mutualism, and antagonism. Markedly, the parasitism we observed between *Ca* and *Sm1*—where slower-dying species die slower at the expense of fast diers—dominated the phase diagram (75% of all outcomes are SpF; Fig. 2E). Thus the model makes a clear, testable prediction: across several species pairs, parasitism of the fast-dier by the slow-dier should be the prevalent interspecies interaction in the death phase.

### Parasitism of the fast-dier by the slow-dier is the prevalent ecological interaction across several species pairs

To test this prediction, we assembled a diverse panel of eight soil and enteric bacterial isolates and characterized their monoculture dynamics, both during growth on glycerol and during the subsequent death phase under carbon starvation. These species showed a wide range of death rates, but in every case we observed that death was exponential (Fig. 3A, SI). Since *E. coli* exponential death under starvation has been shown to emerge from a balance between maintenance demands and necromass recycling, this suggests this emergent mechanism might extend to several other species. Unexpectedly, a species’ death rate was seemingly negatively correlated with its growth rate: the fastest growers were the slowest diers (Fig. 3A). This observation is consistent with our model (see SI) and is distinct from the growth–death trade-off reported within *E. coli* across nutrient conditions, where faster growth comes at the cost of faster death [50]. In contrast, we find that when we compare across species in the same nutrient conditions, it is the fastest growers that instead survived starvation best.

**Figure 3:**
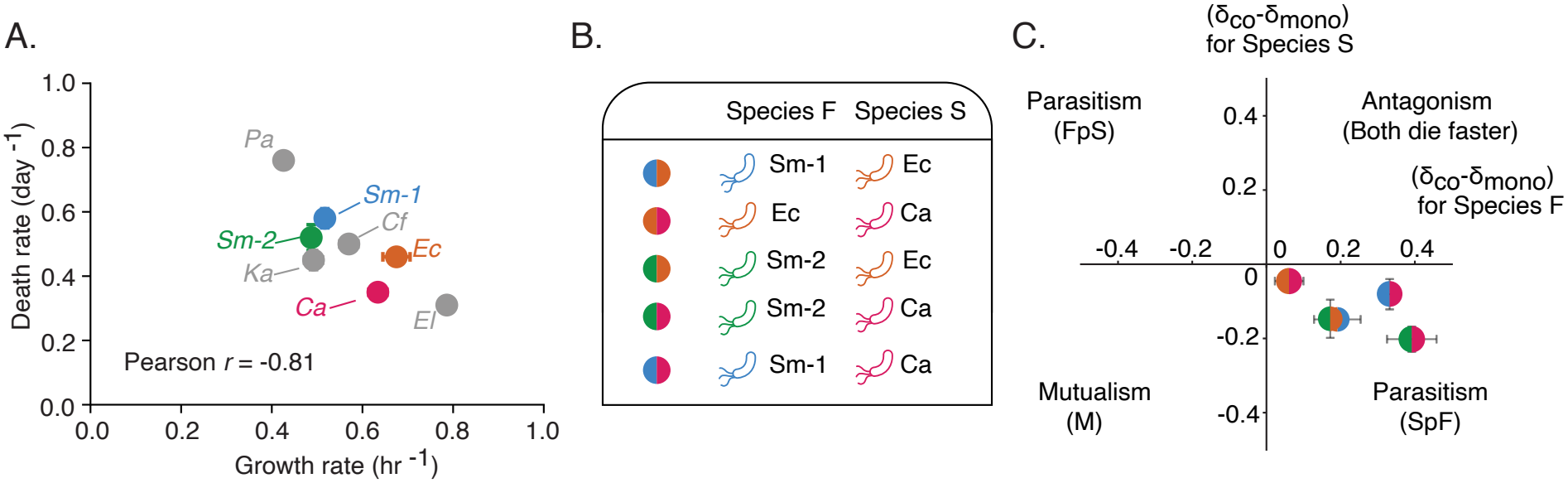
Parasitism is the prevalent ecological interaction across several species pairs. **A**. Experimental measurements of monoculture growth rates (in hr*^−^*^1^ on the x-axis) and death rates (in day*^−^*^1^) on the y-axis exhibit a negative correlation in our species set (Pearson’s *r* = *−*0.81, *p*-value = 0.01) **B**. Table with co-culture pair members classified into species S (slow-dier) and F (fast-dier) for each pair based on ranked ordering from panel **A**. **C**. A summary plot of the difference in death rates in co-culture and monoculture between species S (y-axis) and species F (x-axis), color referenced in **B**, to classify the ecological outcomes during the death phase (*∼*6 days) into one of the quadrants representing different ecological outcomes (mean*±*sem plotted for *N* between 2 and 3 replicates depending on species pair). All our outcomes from co-culture experiments lie in the quadrant corresponding to the slow-dier parasitizing on the fast-dier, in line with the model prediction.

For our co-culture experiments, we selected four distinct strains from the following species— *Citrobacter amalonaticus* (Ca), *Escherichia coli* (Ec), and two strains of *Serratia marcescens* (Sm1 and Sm2)—with a clear rank order of monoculture death rates (Fig. 3A). This yielded five testable pairs: *Sm1–Ec, Ec–Ca, Ec–Sm2, Sm2–Ca,* and *Sm1–Ca*. The sixth pair (*Sm1–Sm2*) could not be tested because both strains produce red colonies and could not be distinguished via plating. For each pair, we inoculated the two species together so that they reached roughly equal densities upon glycerol exhaustion and then tracked their death dynamics by daily plating (Methods).

To summarize the co-culture outcomes across all pairs, we plotted the difference between co-culture and monoculture death rates, *δ*_co_ *− δ*_mono_ for the slow-dier (labeled S) against the same quantity for the fast-dier (labeled F) (Fig. 3C). In this representation, slow-dying-slow parasitism falls in the fourth quadrant (*δ*_co_ *< δ*_mono_ for species S, *δ*_co_ *> δ*_mono_ for species F).

Four out of five pairs lay squarely in this quadrant; the remaining pair (*Ec–Ca*) lay close to the origin, consistent with no interspecies interaction during death. Importantly, no pairs exhibited mutualism or antagonism. These results strongly support the model’s prediction that slow-dying-slower parasitism is the dominant interspecies interaction during the death phase.

### Model with slow nutrient release from dead cells explains transition to long-term stationary phase

Our model captures the prevalence of parasitism during co-culture death dynamics, but it has a clear limitation: it predicts that populations will continue to die exponentially until extinction (Fig. 2B). In reality, batch cultures eventually settle into a long-term stationary phase (LTSP) [8] and can persist for weeks to months without additional nutrient supplementation. The model’s inability to capture LTSP suggests that it is missing a key ingredient relevant at long times.

The missing ingredient, we propose, is a slower timescale of nutrient release. In the model so far, dead cells rapidly release nutrients into a shared pool *R* upon death. But dead cells also contain nutrients locked in macromolecular complexes that require slow enzymatic breakdown before becoming bioavailable [51–57]. To incorporate this, we added a slow release of resource *R* from dead cells, which accumulate and slowly release nutrients into the shared pool (Fig. 4A, Methods). Simulations showed that early in the death phase, rapid release from freshly dying cells dominates and the model continues to predict the same exponential dynamics as before. But as the viable cell population dwindles, slowly released nutrients from dead cells accumulate. As a result, *R* starts to rise and pushes the dying population toward zero net death (Fig. 4B). This eventually stabilizes the remaining viable population at a fixed density *N_∞_* = *εY N*_0_*/β*, where *ε* is the rate of slow nutrient release and *N*_0_ is the initial population density before death (see SI). Importantly, the model suggests that the settling density during LTSP, *N_∞_*, is directly proportional to the initial density, *N*_0_, at the onset of the death phase, because denser cultures build larger necromass reservoirs. Consistent with this, Takano *et al.* [58] found that *E. coli* cultures starved at higher densities settled at higher LTSP densities. Slow nutrient release from dead cells is thus a simple mechanism for starving cultures to transition to long-term stationary phase.

**Figure 4:**
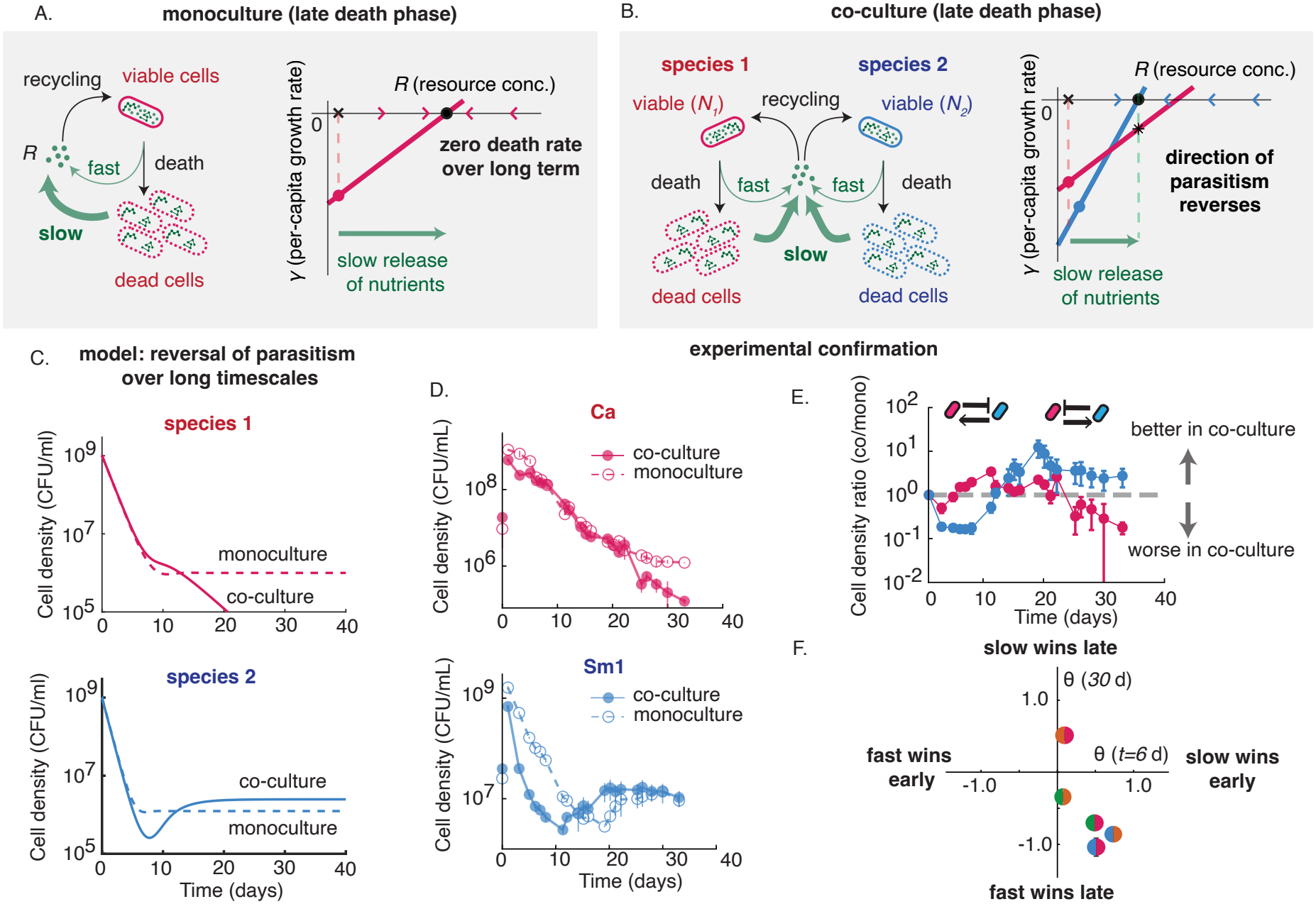
Direction of parasitism frequently reverses in long-term stationary phase. **A.** Schematic of the death phase in monoculture: nutrients enter the necromass pool ***R*** either instantly or, if more complex, via slow breakdown at rate *ɛ* (see Methods). The maintenance curve *γ*(*R*) (see Fig. 2B) shows that slow nutrient release shifts the resource concentration rightward (green arrow), moving the fixed point from the exponential death rate (black cross) to net-zero death rate (black circle). **B.** In the two-species model, slow nutrient release causes the *γ* vs. R lines for the two species to cross, reversing the interaction: the fixed point shifts from the red species parasitizing blue (black cross) to blue parasitizing red (black circle) during the long-term stationary phase (LTSP). **C.** Co-culture population dynamics for the example pair in **B. D.** The *Ca-Sm1* death experiment from Fig. 1 extended to ∼1 month, revealing divergent monoculture and coculture dynamics in LTSP for both species. The mean cell densities across *N* =3 replicates are plotted over time. **E.** Fold change in cell density (coculture vs. monoculture) for both species reveals a timescale-dependent reversal in interaction direction (mean*±*sem plotted for *N* =3 replicates). **F.** *θ*(*t*) quantifies switching direction and magnitude across all 5 pairs. *θ*(*t*=6 days) vs. *θ*(*t*=30 days) is plotted (mean*±*sem plotted for *N* between 2 and 3 replicates depending on species pair), with axis and quadrant annotations indicating interaction direction (early/late) and the identity of the winner (slow/fast grower).

### Model predicts a switch in the direction of parasitism during long-term death phase, confirmed by experiments

Extending our model with slow nutrient release to two-species co-cultures revealed a striking new prediction. If the maintenance curves *γ*(*R*) of two species cross, the identity of the parasite should reverse later in the co-culture (Fig. 4C). This reversal occurs due to the slow accumulation of the shared resource, specifically when its concentration *R* exceeds the point where both species’ death rates intersect. Such an intersection would be typical in case of a trade-off between maintenance rates *β* and yields *Y* in the model (see SI). In this case, the model predicts that early during the death phase, the slower dier would parasitize the faster dier (dark gray in Fig. 4C), but later as the co-culture transitions to LTSP, the faster dier would instead parasitize the slower dier (light gray in Fig. 4C).

We experimentally tested this prediction by extending the *Sm1–Ca* co-culture experiment from roughly a week to more than a month (Fig. 4D). During the first two weeks, *Ca* (the slower dier) parasitized *Sm1* and died slower than its monoculture death rate, consistent with our previous measurements and predictions. Around the end of the second week, this pattern reversed: *Sm1* stopped dying while *Ca* population densities continued to decrease, eventually leading to *Sm1* becoming the dominant species in the co-culture over the following month (Fig. 4E). Thus, during long-term stationary phase *Sm1* parasitized *Ca*. We observed a similar switch in the direction of parasitism across 4 out of the 5 species pairs we tested, consistent with the model’s prediction (Fig. 4F). These results show that the direction of interspecies parasitism often reverses as co-cultures enter the long-term stationary phase.

## Discussion

Our study provides evidence for ecological interactions between species during death and the long-term stationary phase (LTSP). We find that these interactions are dynamic: earlier during the death phase, the slower-dying species consistently parasitizes the faster-dying species. At longer timescales, the direction of parasitism can reverse, and the faster-dying species in monoculture can ultimately be the only persistent winner. We explain these results using a minimal consumer-resource model in which dead cells release nutrients into a shared pool, which species compete for. Taken together, we highlight that a species’ survival during prolonged starvation depends not only on its own physiology, but also on which species it is starving with and for how long.

Our findings offer a new perspective on the LTSP and the GASP (growth advantage in stationary phase) phenotype. The prevailing explanation for the LTSP invokes evolution: jackpot mutants with enhanced nutrient scavenging ability arise and sweep through the population in successive waves, maintaining roughly constant cell density [8, 39, 59]. Our study suggests a complementary, non-evolutionary mechanism: the slow release of hard-to-degrade nutrients from dead cells can itself drive the transition from death phase to LTSP. Takano *et al.* also observed a threshold, below which an *E. coli* culture went extinct rather than entering LTSP [58]. Our model provides an alternate explantion why: recycling buffers death at a rate proportional to viable density, so sparse cultures may die out before slowly released nutrients accumulate enough to sustain survivors. Understanding the interplay between such deterministic resource dynamics and stochastic mutant emergence is an important direction for future work. In particular, the slow-release mechanism is inherently transient, as the reservoir of dead cells is finite.

More broadly, our results connect to a growing body of work showing that necromass recycling shapes microbial communities across diverse contexts. In biofilms, cross-feeding of necromass contributes to antibiotic persistence [60], and death by phosphorus starvation fuels biofilm expansion from nutrients released by dead cells in the interior [61]. In soil communities, necromass from species-rich communities can support diverse downstream communities through resource partitioning [62]. Recent work has also identified specific proteases in bacteria that digest the *E. coli* proteome during the stationary phase, providing a molecular basis for nutrient recycling [63]. Furthermore, incorporating physiology from other life-cycle phases has begun to shed light on a more nuanced picture of microbial ecology [64–67]. Beyond starvation, collective survival strategies that depend on density and nutrient release have been observed in yeast populations under thermal stress [68]. Together with our findings, these studies suggest that the ecological consequences of cell death are widespread and may be a general feature of microbial community dynamics.

Our model makes several simplifying assumptions that could be relaxed in future work. First, we assume all species release the same singular resource upon death. In reality, different species have distinct biomass compositions, and death likely releases multiple resources with varying bioavailability. This could expand the range of possible ecological outcomes and raise the possibility of shared and private nutrients within the community necromass pool—a form of niche partitioning mediated by death rather than growth. Second, we assume that resource competition is the sole mechanism mediating death-phase interactions. Alternative mechanisms are possible: for instance, antagonistic strategies such as the type VI secretion system can kill competitors and liberate their nutrients [69]. Whether such energetically costly weapons remain viable under severe energy constraints is an open question. Finally, our model predicts additional ecological outcomes beyond just parasitism. Intriguingly, our preliminary experiments reveal signatures of mutualism in some co-cultures, warranting further investigation.

Our interpretation of the model is that these observations provide a stringent test of the necromass-recycling framework rather than a limitation of it. The central claim of the model is not that necromass recycling is the only process occurring in co-cultures, but that a simple recycling-based consumer–resource picture is sufficient to explain the ecological outcomes we observe. Additional mechanisms may certainly coexist, including contact-dependent or contact-independent antagonistic interactions. However, mechanisms based solely on active harming do not, by themselves, explain the persistence benefits observed in co-culture. For a species to exhibit reduced mortality relative to monoculture, some fraction of the biomass released during death must ultimately become biologically accessible and reused. In that sense, nutrient recycling is not an alternative explanation to antagonism, but rather the process through which the ecological consequences of antagonism are realized. More broadly, our framework is agnostic to the upstream cause of cell death. Importantly, the main qualitative outcome predicted by the model is parasitism-like dynamics in which one species dies. Whether death occurs passively through starvation or is accelerated by inhibitory interactions, the resulting biomass release still feeds into the same recycling dynamics captured by the model. The key prediction is therefore determined by how released resources are redistributed across species, rather than by the precise mechanism initiating death more slowly at the expense of another — is broadly consistent with our experiments. The clearest mechanism that could fundamentally violate the assumptions of the framework would be strong antagonism without appreciable resource recovery or reuse. We do not observe evidence for such dynamics in the systems studied here.

While microbial ecology has advanced enormously over the past two decades, this progress has been built almost entirely on studying interactions during growth. Our work shows that the death phase harbors its own ecology—one that is predictable from simple resource-competition principles, yet rich enough to produce dynamic, timescale-dependent outcomes. A complete understanding of microbial community ecology will require accounting for both the feast and the famine phases that occur regularly in nature.

## Acknowledgements

This research was supported by the Schmidt Polymath Award (grant G-21-62100). A.G. acknowledges support from the Ashok and Gita Vaish Junior Researcher Award, the ANRF Ramanujan Fellowship, as well as the DAE, Govt. of India, under project no. RTI4001. We thank Markus Basan, Jana Huisman, Saransh Umale, Hyunseok Lee, and members of the Gore lab for valuable discussions.

## Methods

### Strains

We use *Escherichia coli* strain NCM3722 (ref. [26, 70]) kindly provided by Markus Basan. The other bacteria used in this study were environmental soil isolates selected randomly from the following collections (ref. [28, 71, 72]. 16S Sanger sequencing and taxonomic classification using Greengenes2 [73] identified these isolates as *Raoultella planticola*, *Citrobacter amalonaticus*, *Citrobacter freundii*, *Serratia marcescens*-1, *Serratia marcescens*-2, and *Pantoea agglomerans*. The two *S. marcescens* isolates were obtained from independent sources but share *S. marcescens* as their closest taxonomic hit.

### Culture medium

In this work, we use the N-C- minimal medium [74] also used in ref. [25, 26], containing K_2_SO_4_ (1g), K_2_HPO_4_ *·* 3 H_2_O (17.7g), KH_2_PO_4_ (4.7g), MgSO_4_ *·* 7 H_2_O (0.1g) and NaCl (2.5g) per liter. This medium was supplemented with 20 mM NH_4_Cl and 5 mM glycerol as the nitrogen and carbon sources, respectively. All chemicals used were sourced from Millipore-Sigma.

### Growth curves in batch culture

We use the batch culture growth curve monitoring protocol, as described in [16], with some modifications. All batch culture growth was performed in a 37°C incubator, with an Eppendorf Innova 2050 shaker at 250 rpm. The culture volume was 5 mL in 18 mm × 150 mm test tubes to ensure proper aeration. We carried out the experiment in three steps[25]: seed culture in LB (Luria-Bertani) broth, pre-culture, and experimental culture in identical N-C- minimal medium supplemented with 5 mM glycerol and 20 mM NH_4_Cl. For seed culture, one colony from a fresh LB agar plate was inoculated into liquid LB and cultured at 37°C with shaking. After 4-5 hrs, cells were diluted into N+C+ minimal medium and cultured overnight at 37°C in a (preculture), so that the overnight culture remained in exponential growth for *∼*10 doublings. Cells from the overnight pre-culture were further diluted 10-fold into fresh N+C+ minimal medium (experimental culture). Following this, OD600 was monitored every half hour throughout the experimental culture in a Thermo Scientific Spectronic GENESYS 20 spectrophotometer.

### Monoculture growth/death protocol

Prior to starting experiments, cells were streaked on an LB agar plate from a *−*80 *^◦^*C glycerol stock. Growth was carried out in three steps following a previously established protocol: seed culture, pre-culture, and experimental culture, each performed at 37 *^◦^*C in a VWR shaker incubator at 250 rpm [25]. Individual microbes were grown in batch culture in borosilicate glass test tubes (18 *×* 150 mm, Fisher Scientific) with polypropylene Kim-Kap closures (Kimble Chase) in a VWR shaker incubator maintained at 37 *^◦^*C and 50% humidity, and sealed with Parafilm M to prevent evaporation. Seed cultures in Luria-Bertani broth (LB) were started from individual colonies selected from a LB agar plate, grown to saturation, and used to inoculate cultures in minimal N-C- medium supplemented with glycerol (C_3_H_5_(OH)_3_) and ammonium chloride (NH_4_Cl). Dilutions from seed to N+C+ medium were selected to prevent cultures from saturating overnight, ensuring continuous exponential growth. The next day, cultures were diluted into fresh minimal medium (N+C+) and grown for at least three doublings before naturally depleting glycerol and entering the death phase.

### Coculture growth/death protocol

The same minimal medium (N-C-) was used for these experiments as the monocultures, supplemented with glycerol and ammonium chloride. Individual microbes were grown in batch cultures in glass test tubes (Fisher Scientific) with polypropylene Kim-Kap closures in a VWR shaker incubator maintained at 37 *^◦^*C and 50% humidity, and sealed with Parafilm M to prevent evaporation. Seed cultures for both species in the co-culture in LB medium were started from individual colonies selected from an LB agar plate, grown to saturation, and used to inoculate cultures in minimal N-C- medium supplemented with glycerol and ammonium chloride. Dilutions from seed to N+C+ medium were chosen so that cultures did not saturate overnight, ensuring continuous exponential growth. The next day, both species’ monocultures were diluted into fresh minimal medium (N+C+) and grown for at least five doublings before naturally depleting glycerol and entering the death phase. Experiments were done with at least 2 replicates per co-culture. The inoculation volume for each species was calculated, constraining for a specific target abundance upon glycerol exhaustion. (See SI Section A.)

### Viability counting

All samples were diluted in fresh Corning Phosphate-buffered saline (1*×*) using a multichannel pipette, and the diluted samples were plated at different dilutions using spot plating. The liquid was spotted manually onto a fresh LB agar plate and incubated for 48 hours before colonies were counted manually under a Leica M60 Stereo Microscope on a transmitted-light base with an adjustable mirror, using a marker and counter.

### Modeling

Viable cells take up resource *R* in the form of necromass (dead cells) at a rate *r* with yield *Y* to meet their maintenance energy demand *β* (see SI for more details). Cells that cannot meet this demand die and add to the shared resource pool *R*. We further assume that the per capita growth rate of a species *γ* depends linearly on the concentration of this shared resource *R* (Fig. 2A), which is appropriate in the low-resource concentration limit of Monod-growth relevant to starvation [9]. We assume that *γ* crosses zero at a finite resource concentration, consistent with experimental measurements of a minimum substrate concentration for growth [46, 49]. For simplicity, we also assume that each dead cell releases one unit of the shared resource *R*. The model is described as:

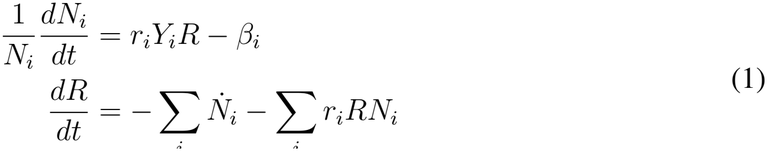

with parameters *N*_1_(0) = *N*_2_(0) = 10^9^, *Y*_1_ = *Y*_2_ = 0.2, *β*_1_ = 1.4, *β*_2_ = 0.4, *r*_1_ = 0.5 *τ^−^*^1^, *r*_2_ = *τ^−^*^1^, *τ* = 10^8.5^, *D*(0) = 2.5*τ*. Dynamics figures were generated by numerically integrating the ODEs in MATLAB using the *ode23tb* solver. The phase diagram Fig. 2E was constructed by classifying a 2000 *×* 2000 grid over *β*_1_*/β*_2_ and *r*_1_*/r*_2_ using analytical inequalities; full details are described in the SI text.

Next, we extend our framework to LTSP dynamics in monocultures and co-cultures by incorporating the missing ingredient of slow nutrient release, which is relevant at long times. For the slow-release case, dead cells *N_d,i_* release complex resources at rate *ɛ*:

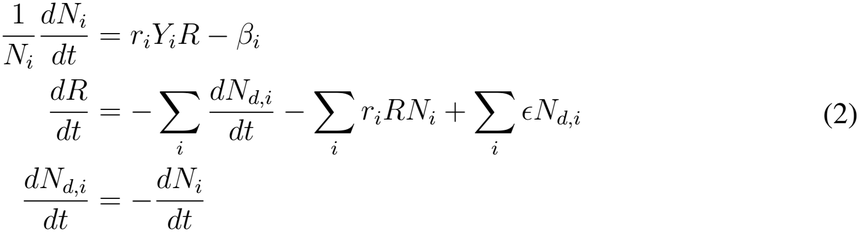

with parameters *N*_1_(0) = *N*_2_(0) = 10^9^, *Y*_1_ = 0.2, *Y*_2_ = 0.1, *β*_1_ = 1.61, *β*_2_ = 1.0, *r*_1_ = 1.19*τ^−^*^1^, *r*_2_ = 1 *τ^−^*^1^, *ε* = 10*^−^*^2^, *τ* = 10^6^, with dynamics again solved using *ode23tb*.

## References

[1] Yinon M. Bar-On, Rob Phillips, and Ron Milo. The biomass distribution on Earth. Proceedings of the National Academy of Sciences, 115(25):6506–6511, June 2018.

[2] Paul G. Falkowski, Tom Fenchel, and Edward F. Delong. The Microbial Engines That Drive Earth’s Biogeochemical Cycles. Science, 320(5879):1034–1039, May 2008.

[3] Manoshi S. Datta, Elzbieta Sliwerska, Jeff Gore, Martin F. Polz, and Otto X. Cordero. Microbial interactions lead to rapid micro-scale successions on model marine particles. Nature Communications, 7(1):11965, June 2016.

[4] Tim N. Enke, Manoshi S. Datta, Julia Schwartzman, Nathan Cermak, Désirée Schmitz, Julien Barrere, Alberto Pascual-García, and Otto X. Cordero. Modular Assembly of Polysaccharide-Degrading Marine Microbial Communities. Current Biology, 29(9):1528–1535.e6, 2019.

[5] Tori M. Hoehler and Bo Barker Jørgensen. Microbial life under extreme energy limitation. Nature Reviews Microbiology, 11(2):83–94, February 2013.

[6] Bo Barker Jørgensen and Antje Boetius. Feast and famine — microbial life in the deep-sea bed. Nature Reviews Microbiology, 5(10):770–781, October 2007.

[7] Michael A Savageau. Escherichia coli Habitats, Cell Types, and Molecular Mechanisms of Gene Control | The American Naturalist: Vol 122, No 6. The American Naturalist, 1983.

[8] Steven E. Finkel. Long-term survival during stationary phase: evolution and the GASP phenotype. Nature Reviews Microbiology, 4(2):113–120, February 2006.

[9] Jacques Monod. THE GROWTH OF BACTERIAL CULTURES. Annual Review of Microbiology, 3(Volume 3, 1949):371–394, October 1949.

[10] M. Schaechter, O. MaalØe, and N. O. Kjeldgaard. Dependency on Medium and Temperature of Cell Size and Chemical Composition during Balanced Growth of Salmonella typhimurium. Microbiology, 19(3):592–606, 1958.

[11] N. O. Kjeldgaard, O. MaalØe, and M. Schaechter. The Transition Between Different Physiological States During Balanced Growth of Salmonella typhimurium. Microbiology, 19(3):607–616, 1958.

[12] Frederick C. Neidhardt and Boris Magasanik. Studies on the role of ribonucleic acid in the growth of bacteria. Biochimica et Biophysica Acta, 42:99–116, January 1960.

[13] David Kennell and Boris Magasanik. The relation of ribosome content to the rate of enzyme synthesis in *Aerobacter aerogenes*. Biochimica et Biophysica Acta, 55(1):139– 151, January 1962.

[14] Matthew Scott and Terence Hwa. Bacterial growth laws and their applications. Current Opinion in Biotechnology, 22(4):559–565, August 2011.

[15] Matthew Scott and Terence Hwa. Shaping bacterial gene expression by physiological and proteome allocation constraints. Nature Reviews Microbiology, 21(5):327–342, May 2023.

[16] Conghui You, Hiroyuki Okano, Sheng Hui, Zhongge Zhang, Minsu Kim, Carl W. Gunderson, Yi-Ping Wang, Peter Lenz, Dalai Yan, and Terence Hwa. Coordination of bacterial proteome with metabolism by cyclic AMP signalling. Nature, 500(7462):301–306, August 2013.

[17] Markus Basan, Sheng Hui, Hiroyuki Okano, Zhongge Zhang, Yang Shen, James R. Williamson, and Terence Hwa. Overflow metabolism in Escherichia coli results from efficient proteome allocation. Nature, 528(7580):99–104, December 2015.

[18] Markus Basan, Tomoya Honda, Dimitris Christodoulou, Manuel Hörl, Yu-Fang Chang, Emanuele Leoncini, Avik Mukherjee, Hiroyuki Okano, Brian R. Taylor, Josh M. Silverman, Carlos Sanchez, James R. Williamson, Johan Paulsson, Terence Hwa, and Uwe Sauer. A universal trade-off between growth and lag in fluctuating environments. Nature, 584(7821):470–474, August 2020.

[19] Allan Campbell. SYNCHRONIZATION OF CELL DIVISION. Bacteriological Reviews, 21(4):263–272, December 1957.

[20] Edward A. Steinhaus and Jorgen M. Birkeland. Studies on the Life and Death of Bacteria: I. The Senescent Phase in Aging Cultures and the Probable Mechanisms Involved. Journal of Bacteriology, 38(3):249–261, September 1939.

[21] L. Harold Stevenson. A case for bacterial dormancy in aquatic systems. Microbial Ecology, 4(2):127–133, June 1977.

[22] K. P. Flint. The long-term survival of Escherichia coli in river water. Journal of Applied Bacteriology, 63(3):261–270, 1987. eprint: https://enviromicro-journals.onlinelibrary.wiley.com/doi/pdf/10.1111/j.1365-2672.1987.tb04945.x.

[23] Penny S. Amy and Richard Y. Morita. Starvation-Survival Patterns of Sixteen Freshly Isolated Open-Ocean Bacteria. Applied and Environmental Microbiology, 45(3):1109– 1115, March 1983.

[24] C A Reeve, A T Bockman, and A Matin. Role of protein degradation in the survival of carbon-starved Escherichia coli and Salmonella typhimurium. Journal of Bacteriology, 157(3):758–763, March 1984.

[25] Severin J. Schink, Elena Biselli, Constantin Ammar, and Ulrich Gerland. Death Rate of E. coli during Starvation Is Set by Maintenance Cost and Biomass Recycling. Cell Systems, 9(1):64–73.e3, July 2019.

[26] Severin Schink, Mark Polk, Edward Athaide, Avik Mukherjee, Constantin Ammar, Xili Liu, Seungeun Oh, Yu-Fang Chang, and Markus Basan. Survival dynamics of starving bacteria are determined by ion homeostasis that maintains plasmolysis. Nature Physics, 20(8):1332–1338, August 2024.

[27] Jonathan Friedman, Logan M. Higgins, and Jeff Gore. Community structure follows simple assembly rules in microbial microcosms. Nature Ecology & Evolution, 1(5):0109, March 2017.

[28] Jana Sanne Huisman, Martina Dal Bello, and Jeff Gore. Microbial communities demonstrate robustness in stressful environments due to predictable composition shifts, March 2026. ISSN: 2692-8205 Pages: 2025.08.21.667681 Section: New Results.

[29] Martina Dal Bello, Hyunseok Lee, Akshit Goyal, and Jeff Gore. Resource–diversity relationships in bacterial communities reflect the network structure of microbial metabolism. Nature Ecology & Evolution, 5(10):1424–1434, October 2021.

[30] Blox Bloxham, Hyunseok Lee, and Jeff Gore. Diauxic lags explain unexpected coexistence in multi-resource environments. Molecular Systems Biology, 18(5):MSB202110630, May 2022.

[31] Christoph Ratzke, Julien Barrere, and Jeff Gore. Strength of species interactions determines biodiversity and stability in microbial communities. Nature Ecology & Evolution, 4(3):376–383, March 2020.

[32] Karna Gowda, Derek Ping, Madhav Mani, and Seppe Kuehn. Genomic structure predicts metabolite dynamics in microbial communities. Cell, 185(3):530–546.e25, February 2022.

[33] Kiseok Keith Lee, Siqi Liu, Kyle Crocker, Jocelyn Wang, David R. Huggins, Mikhail Tikhonov, Madhav Mani, and Seppe Kuehn. Functional regimes define soil microbiome response to environmental change. Nature, 644(8078):1028–1038, August 2025.

[34] Zihan Wang, Akshit Goyal, Veronika Dubinkina, Ashish B. George, Tong Wang, Yulia Fridman, and Sergei Maslov. Complementary resource preferences spontaneously emerge in diauxic microbial communities. Nature Communications, 12(1):6661, November 2021.

[35] Chang-Yu Chang, Djordje Bajić, Jean C C Vila, Sylvie Estrela, and Alvaro Sanchez. Emergent coexistence in multispecies microbial communities.

[36] Philippe Piccardi, Björn Vessman, and Sara Mitri. Toxicity drives facilitation between 4 bacterial species. Proceedings of the National Academy of Sciences, 116(32):15979– 15984, August 2019.

[37] Steven E. Finkel and Roberto Kolter. Evolution of microbial diversity during prolonged starvation. Proceedings of the National Academy of Sciences, 96(7):4023–4027, March 1999.

[38] Erik R. Zinser and Roberto Kolter. Mutations Enhancing Amino Acid Catabolism Confer a Growth Advantage in Stationary Phase. Journal of Bacteriology, 181(18):5800–5807, September 1999.

[39] Nicole R. Ratib, Fabian Seidl, Ian M. Ehrenreich, and Steven E. Finkel. Evolution in Long-Term Stationary-Phase Batch Culture: Emergence of Divergent Escherichia coli Lineages over 1,200 Days. mBio, 12(1):10.1128/mbio.03337–20, January 2021.

[40] María Mercedes Zambrano and Roberto Kolter. GASPing for Life in Stationary Phase. Cell, 86(2):181–184, July 1996.

[41] Sarit Avrani, Sophia Katz, and Ruth Hershberg. Adaptations Accumulated under Prolonged Resource Exhaustion Are Highly Transient. mSphere, 5(4):10.1128/msphere.00388–20, August 2020.

[42] Michael J. Farrell and Steven E. Finkel. The Growth Advantage in Stationary-Phase PhenotypeConferred by rpoS Mutations Is Dependent on the pH andNutrientEnvironment. Journal of Bacteriology, 185(24):7044–7052, December 2003.

[43] William R. Shoemaker, Stuart E. Jones, Mario E. Muscarella, Megan G. Behringer, Brent K. Lehmkuhl, and Jay T. Lennon. Microbial population dynamics and evolutionary outcomes under extreme energy limitation. Proceedings of the National Academy of Sciences, 118(33):e2101691118, August 2021.

[44] Roberto Kolter, Deborah A. Siegele, and Antonio Tormo. THE STATIONARY PHASE OF THE BACTERIAL LIFE CYCLE. Annual Review of Microbiology, 47(Volume 47, 1993):855–874, October 1993.

[45] Visnja Bacun-Druzina, Zeljka Cagalj, and Kresimir Gjuracic. The growth advantage in stationary-phase (GASP) phenomenon in mixed cultures of enterobacteria. FEMS Microbiology Letters, 266(1):119–127, January 2007.

[46] Andy Phaiboun, Yiming Zhang, Boryung Park, and Minsu Kim. Survival Kinetics of Starving Bacteria Is Biphasic and Density-Dependent. PLOS Computational Biology, 11(4):e1004198, April 2015.

[47] K Kovárová, A J Zehnder, and T Egli. Temperature-dependent growth kinetics of Escherichia coli ML 30 in glucose-limited continuous culture. Journal of Bacteriology, 178(15):4530–4539, August 1996.

[48] Karin Kovárová-Kovar and Thomas Egli. Growth Kinetics of Suspended Microbial Cells: From Single-Substrate-Controlled Growth to Mixed-Substrate Kinetics. Microbiology and Molecular Biology Reviews, 62(3):646–666, September 1998.

[49] Hans Peter Füchslin, Christian Schneider, and Thomas Egli. In glucose-limited continuous culture the minimum substrate concentration for growth, smin, is crucial in the competition between the enterobacterium Escherichia coli and Chelatobacter heintzii, an environmentally abundant bacterium. The ISME Journal, 6(4):777–789, April 2012.

[50] Elena Biselli, Severin Josef Schink, and Ulrich Gerland. Slower growth of Escherichia coli leads to longer survival in carbon starvation due to a decrease in the maintenance rate. Molecular Systems Biology, 16(6):MSB209478, June 2020.

[51] Paige M. Hansen, Yao Zhang, Ksenia Guseva, Christina Kaiser, and M. Francesca Cotrufo. Microbial community regulation of extracellular enzyme production can mediate patterns of particulate and mineral-associated organic matter accumulation in undersaturated soils. Soil Biology and Biochemistry, 214:110056, March 2026.

[52] Kate M. Buckeridge, Kelly E. Mason, Niall P. McNamara, Nick Ostle, Jeremy Puissant, Tim Goodall, Robert I. Griffiths, Andrew W. Stott, and Jeanette Whitaker. Environmental and microbial controls on microbial necromass recycling, an important precursor for soil carbon stabilization. Communications Earth & Environment, 1(1):36, October 2020.

[53] Kate M. Buckeridge, Kelly E. Mason, Nick Ostle, Niall P. McNamara, Helen K. Grant, and Jeanette Whitaker. Microbial necromass carbon and nitrogen persistence are decoupled in agricultural grassland soils. Communications Earth & Environment, 3(1):114, May 2022.

[54] Parag Bhople, Katharina Keiblinger, Ika Djukic, Dong Liu, Franz Zehetner, Sophie Zechmeister-Boltenstern, Rainer Georg Joergensen, and Rajasekaran Murugan. Microbial necromass formation, enzyme activities and community structure in two alpine elevation gradients with different bedrock types. Geoderma, 386:114922, March 2021.

[55] Xiaofei Liu, Ye Tian, Jakob Heinzle, Erika Salas, Steve Kwatcho-Kengdo, Werner Borken, Andreas Schindlbacher, and Wolfgang Wanek. Long-term soil warming decreases soil microbial necromass carbon by adversely affecting its production and decomposition. Global Change Biology, 30(6):e17379, 2024. eprint: https://onlinelibrary.wiley.com/doi/pdf/10.1111/gcb.17379.

[56] Federico Baltar, Daniele De Corte, and Taichi Yokokawa. Bacterial Stress and Mortality may be a Source of Cell-free Enzymatic Activity in the Marine Environment. Microbes and Environments, 34(1):83–88, 2019.

[57] Federico Baltar. Watch Out for the “Living Dead”: Cell-Free Enzymes and Their Fate. Frontiers in Microbiology, 8, January 2018.

[58] Sotaro Takano, Bogna J. Pawlowska, Ivana Gudelj, Tetsuya Yomo, and Saburo Tsuru. Density-Dependent Recycling Promotes the Long-Term Survival of Bacterial Populations during Periods of Starvation. mBio, 8(1):e02336–16, February 2017.

[59] Findlay D. Munro, Elize Ambulte, Claudia M. Hemsley, and Megan Bergkessel. Pseudomonas aeruginosa dynamically prioritizes motility and resource recycling during prolonged starvation. mSystems, 11(4):e01439–25, March 2026.

[60] Xianyi Xiong, Hans G Othmer, and William R Harcombe. Emergent antibiotic persistence in a spatially structured synthetic microbial mutualism. The ISME Journal, 18(1):wrae075, January 2024.

[61] Ziyan Wang, Lingbin Zeng, Shouxian Hu, Qianyu Hu, Yuzhen Zhang, and Jintao Liu. Community-specific cell death sustains bacterial expansion under phosphorus starvation. Nature Chemical Biology, 21(6):867–875, June 2025.

[62] Yi-Qi Hao, Bo-Hui Li, Jia-Yi Chen, Wen-Sheng Shu, and Xin-Feng Zhao. Bacterial necro-mass recycling promotes diversity maintenance in bacterial communities via resource partitioning. Nature Ecology & Evolution, 10(3):580–593, March 2026.

[63] Savannah E. R. Gibson, Isabella Frost, Stephen J. Hierons, Tessa Moses, Wilson C. K. Poon, Stuart A. West, and Martin J. Cann. Bacteria encode post-mortem protein catabolism that enables altruistic nutrient recycling. Nature Communications, 16(1):1400, February 2025.

[64] Kapil Amarnath, Avaneesh V. Narla, Sammy Pontrelli, Jiajia Dong, Jack Reddan, Brian R. Taylor, Tolga Caglar, Julia Schwartzman, Uwe Sauer, Otto X. Cordero, and Terence Hwa. Stress-induced metabolic exchanges between complementary bacterial types underly a dynamic mechanism of inter-species stress resistance. Nature Communications, 14(1):3165, May 2023.

[65] Jonathon L. Baker, Erik L. Hendrickson, Xiaoyu Tang, Renate Lux, Xuesong He, Anna Edlund, Jeffrey S. McLean, and Wenyuan Shi. Klebsiella and Providencia emerge as lone survivors following long-term starvation of oral microbiota. Proceedings of the National Academy of Sciences, 116(17):8499–8504, April 2019.

[66] Bin Liu, Daniel Rios Garza, Didier Gonze, Anna Krzynowek, Kenneth Simoens, Kristel Bernaerts, Annelies Geirnaert, and Karoline Faust. Starvation responses impact interaction dynamics of human gut bacteria Bacteroides thetaiotaomicron and Roseburia intestinalis. The ISME Journal, 17(11):1940–1952, November 2023.

[67] Osnat Weissberg, Dikla Aharonovich, and Daniel Sher. Phototroph-heterotroph interactions during growth and long-term starvation across Prochlorococcus and Alteromonas diversity. The ISME Journal, 17(2):227–237, February 2023.

[68] Diederik S. Laman Trip and Hyun Youk. Yeasts collectively extend the limits of habitable temperatures by secreting glutathione. Nature Microbiology, 5(7):943–954, April 2020.

[69] Astrid K. M. Stubbusch, François J. Peaudecerf, Kang Soo Lee, Lucas Paoli, Julia Schwartzman, Roman Stocker, Marek Basler, Olga T. Schubert, Martin Ackermann, Cara Magnabosco, and Glen G. D’Souza. Antagonism as a foraging strategy in microbial communities. Science, 388(6752):1214–1217, June 2025.

[70] Eric Soupene, Wally C. van Heeswijk, Jacqueline Plumbridge, Valley Stewart, Daniel Bertenthal, Haidy Lee, Gyaneshwar Prasad, Oleg Paliy, Parinya Charernnoppakul, and Sydney Kustu. Physiological studies of Escherichia coli strain MG1655: growth defects and apparent cross-regulation of gene expression. Journal of Bacteriology, 185(18):5611– 5626, September 2003.

[71] Anthony Ortiz, Nicole M Vega, Christoph Ratzke, and Jeff Gore. Interspecies bacterial competition regulates community assembly in the *C. elegans* intestine. The ISME Journal, 15(7):2131–2145, July 2021.

[72] Simon Lax, Clare I. Abreu, and Jeff Gore. Higher temperatures generically favour slower-growing bacterial species in multispecies communities. Nature Ecology & Evolution, 4(4):560–567, April 2020.

[73] Daniel McDonald, Yueyu Jiang, Metin Balaban, Kalen Cantrell, Qiyun Zhu, Antonio Gonzalez, James T. Morton, Giorgia Nicolaou, Donovan H. Parks, Søren M. Karst, Mads Albertsen, Philip Hugenholtz, Todd DeSantis, Se Jin Song, Andrew Bartko, Aki S. Havulinna, Pekka Jousilahti, Susan Cheng, Michael Inouye, Teemu Niiranen, Mohit Jain, Veikko Salomaa, Leo Lahti, Siavash Mirarab, and Rob Knight. Greengenes2 unifies microbial data in a single reference tree. Nature Biotechnology, 42(5):715–718, May 2024.

[74] L N Csonka, T P Ikeda, S A Fletcher, and S Kustu. The accumulation of glutamate is necessary for optimal growth of Salmonella typhimurium in media of high osmolality but not induction of the proU operon. Journal of Bacteriology, 176(20):6324–6333, October 1994.

