## supplementary_figs_S1_to_S12 for "Widespread interspecies parasitism during bacterial death and long-term stationary phase"

#### Contents



| | | |
|---|---|---|
| **A** | **Supplementary figures** | **3** |
| **B** | **Experiment details for co-culture growth and saturation** | **7** |
| **C** | **A simple consumer resource model for death** | **8** |
| **D** | **Relationship between monoculture maximum growth rate and death rate** | **10** |
| **E** | **Numerical simulations** | **12** |
| **F** | **Growth rate vs. resource concentration: motivation for the phase diagram** | **13** |
| **G** | **Parameter space classification and phase diagram** | **15** |
| **H** | **Slow-release necromass model** | **18** |
| **I** | **Feasible region for death-phase reversal of parasitism** | **19** |
| **J** | **Yield asymmetry and the feasible region** | **22** |

### A Supplementary figures

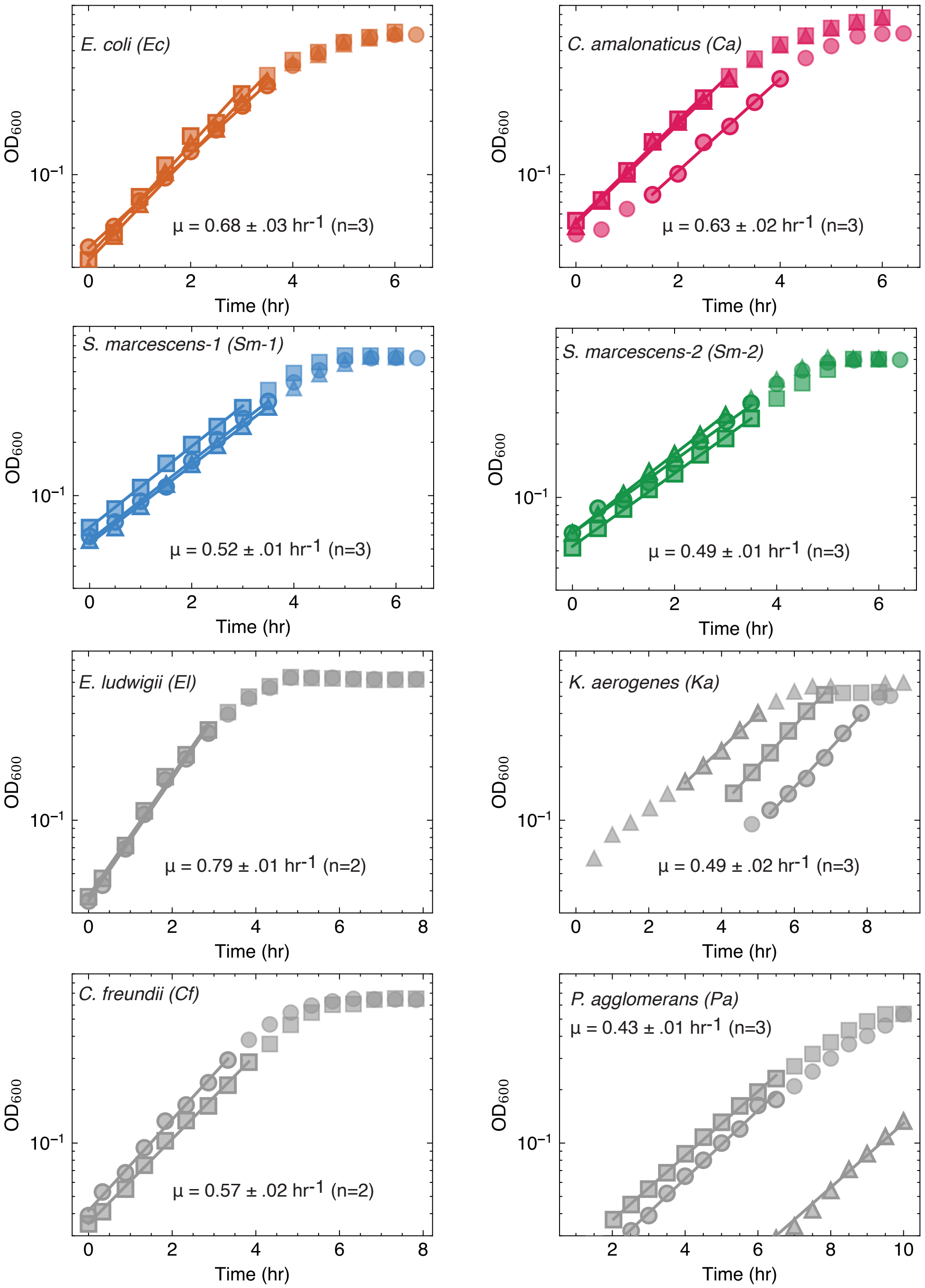



Figure S1: Growth curves of the strains used in Fig.**??**A in N-C- medium supplemented with 5mM glycerol and 20mM $NH_4Cl$. Each curve for a given species is a replicate run. The number of replicates per species is indicated in the plot next to the reported growth rate.

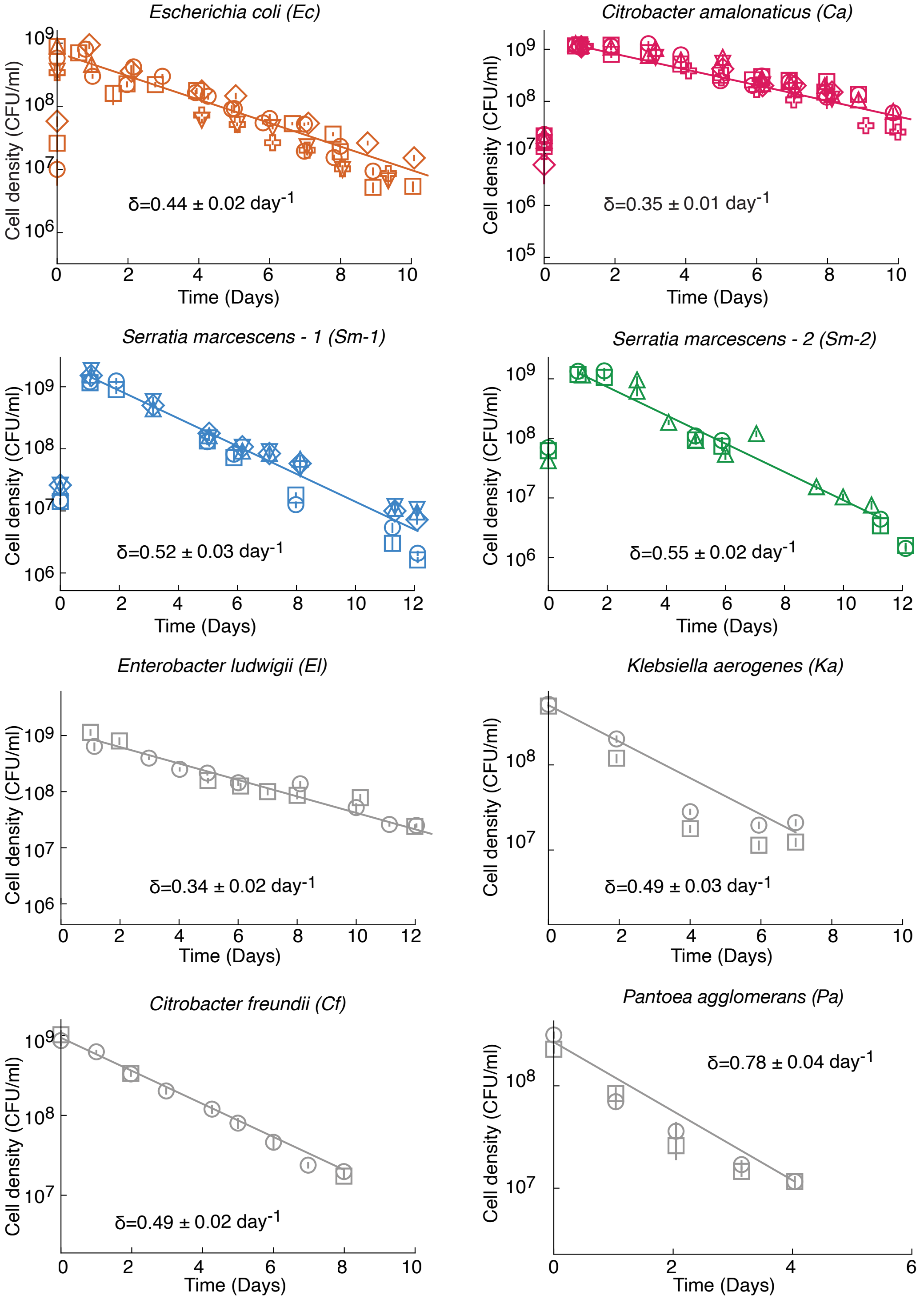


Figure S2: Death curves of the strains used in Fig.**??**A in N-C- medium supplemented with 5mM glycerol and 20mM $NH_4Cl$. Each set of markers for a given species represents a replicate run. The mean death rate is reported on the plot.

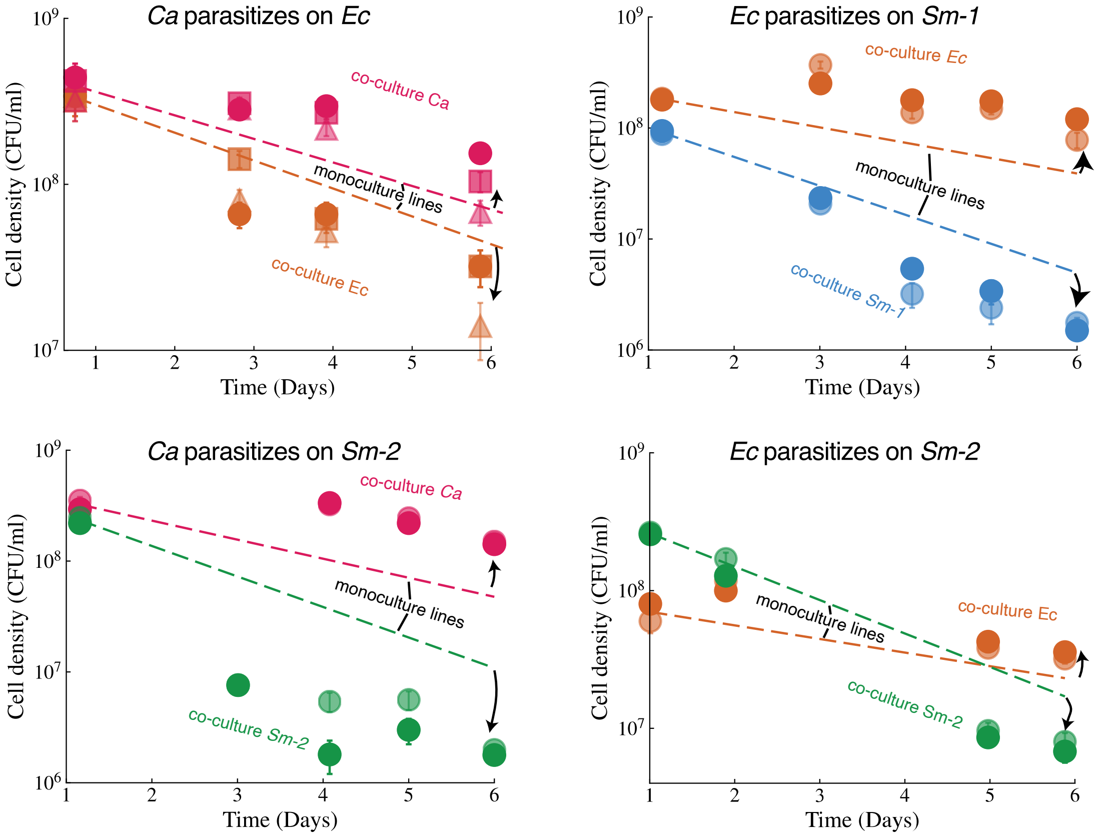


Figure S3: Co-culture dynamics for species during the early death phase ( 6 days) across pairs show parasitism where the slow-dier benefits at the expense of the fast-dier–dashed lines are monoculture fits, and data points are co-culture densities across replicates.

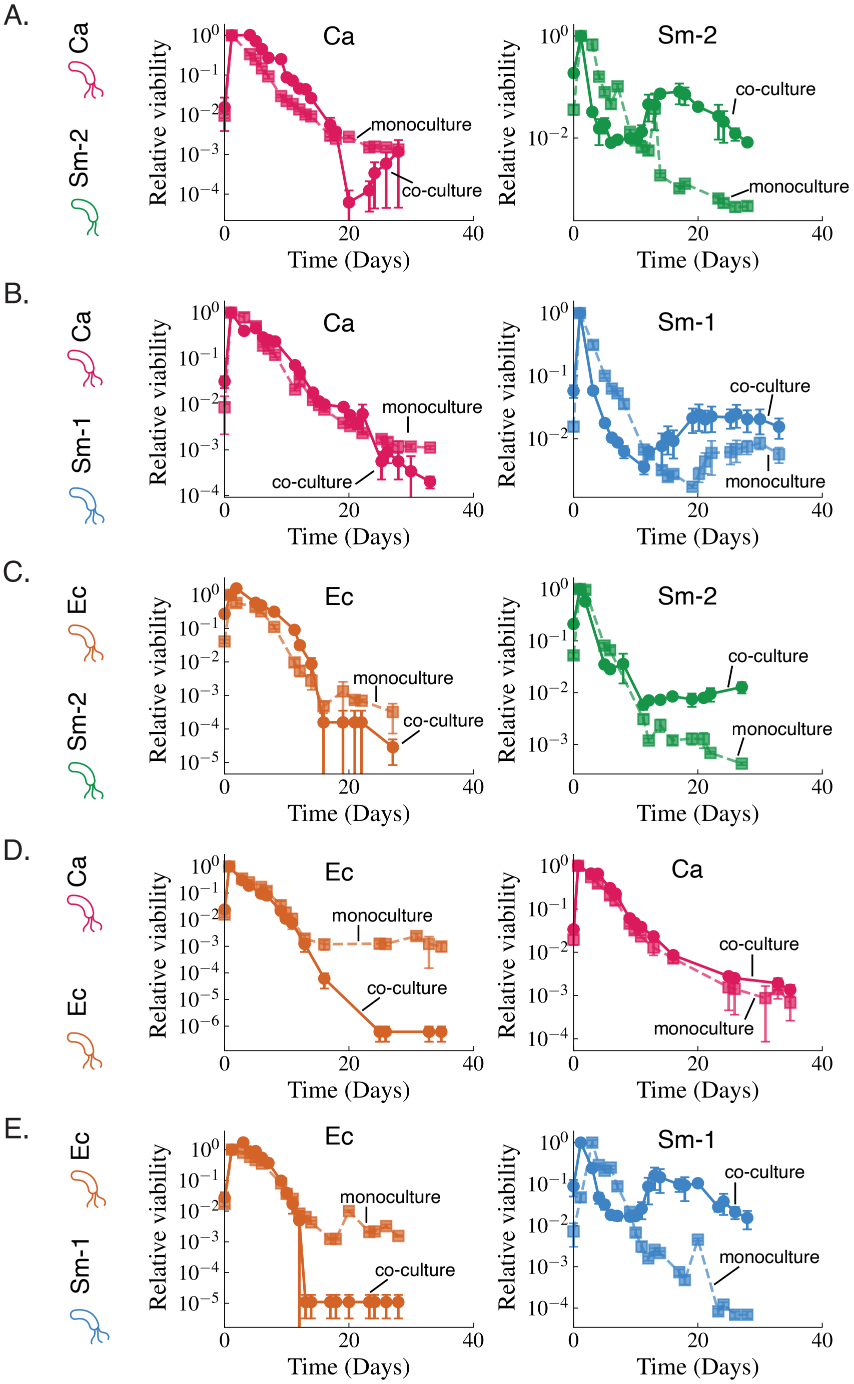



Figure S4: Co-culture relative viability dynamics for both species during the late death phase ($\sim$30 days). Across 5 pairs of species, dynamics in co-culture differ from their respective monocultures in a timescale-dependent manner (dashed lines connecting light-shaded points are monocultures and solid lines connecting solid points are co-culture dynamics).

### B Experiment details for co-culture growth and saturation

#### Derivation of Inoculation Volumes

We solve for the inoculation volumes $x_1$ and $x_2$ (in mL) of each species' preculture stock needed to prepare a coculture of total volume $V = 5$ mL. When added to the well, each volume $x_i$ is diluted into $V$, giving an effective initial cell density of $\mathrm{OD}_i \cdot x_i/V$ for species $i$. We require two conditions to be satisfied simultaneously.

Condition 1 — Target abundance ratio at saturation. We wish species 1 and 2 to be present at ratio $r$ (cells of species 1 per cell of species 2) at saturation time $t_{\text{sat}}$. Since each species grows exponentially from its diluted inoculum, the ratio of final cell densities gives:

$$\frac{x_1}{x_2} = r \, \frac{\mathrm{OD}_2}{\mathrm{OD}_1} \, e^{(g_2 - g_1) t_{\text{sat}}} \tag{1}$$

Condition 2 — Total resource depletion. Each species consumes resource in proportion to the biomass it produces from its diluted inoculum. The total resource consumed across both species must equal the initial resource concentration $c_0$ in the culture:

$$\frac{\mathrm{OD}_1 \, x_1}{V \, Y_1} \, e^{g_1 t_{\text{sat}}} + \frac{\mathrm{OD}_2 \, x_2}{V \, Y_2} \, e^{g_2 t_{\text{sat}}} = c_0 \tag{2}$$

where $Y_i$ is the yield coefficient of species $i$ (biomass OD per unit resource). This holds under the approximation $e^{g_i t_{\text{sat}}} \gg 1$, i.e. inoculum biomass is negligible relative to final biomass, which is well satisfied here (e.g. $e^{0.62 \times 6} \approx 41$). Since $V$ is a fixed constant, we absorb it into an effective resource parameter $\tilde{c}_0 \equiv c_0 V$, and write:

$$\frac{\mathrm{OD}_1 \, x_1}{Y_1} \, e^{g_1 t_{\text{sat}}} + \frac{\mathrm{OD}_2 \, x_2}{Y_2} \, e^{g_2 t_{\text{sat}}} = \tilde{c}_0 \tag{3}$$

Solving for $x_2$. From (1), express $x_1$ in terms of $x_2$:

$$x_1 = x_2 \cdot \frac{r \, \mathrm{OD}_2}{\mathrm{OD}_1} \, e^{(g_2 - g_1) t_{\text{sat}}} \tag{4}$$

Substituting (4) into (3):

$$x_2 \cdot \frac{r \, \mathrm{OD}_2}{\mathrm{OD}_1} \, e^{(g_2 - g_1) t_{\text{sat}}} \cdot \frac{\mathrm{OD}_1}{Y_1} \, e^{g_1 t_{\text{sat}}} + \frac{x_2 \, \mathrm{OD}_2}{Y_2} \, e^{g_2 t_{\text{sat}}} = \tilde{c}_0 \tag{5}$$

The $\mathrm{OD}_1$ terms cancel and the exponentials in the first term combine to give $e^{g_2 t_{\text{sat}}}$:

$$x_2 \, \mathrm{OD}_2 \, e^{g_2 t_{\text{sat}}} \left( \frac{r}{Y_1} + \frac{1}{Y_2} \right) = \tilde{c}_0 \tag{6}$$

$$x_2 \, \mathrm{OD}_2 \, e^{g_2 t_{\text{sat}}} \cdot \frac{Y_1 + r \, Y_2}{Y_1 Y_2} = \tilde{c}_0 \tag{7}$$

$$\boxed{x_2 = \frac{\tilde{c}_0 \, Y_1 Y_2}{\mathrm{OD}_2 \, e^{g_2 t_{\mathrm{sat}}} (Y_1 + r \, Y_2)}} \tag{8}$$

Solving for $x_1$. Substituting (8) back into (4):

$$x_1 = \frac{\tilde{c}_0 \, Y_1 Y_2}{\mathrm{OD}_2 \, e^{g_2 t_{\mathrm{sat}}} (Y_1 + r Y_2)} \cdot \frac{r \, \mathrm{OD}_2}{\mathrm{OD}_1} \, e^{(g_2 - g_1) t_{\mathrm{sat}}} \tag{9}$$

$$\boxed{x_1 = \frac{\tilde{c}_0 \, r \, Y_1 Y_2 \, e^{(g_2 - g_1) t_{\mathrm{sat}}}}{\mathrm{OD}_1 \, e^{g_2 t_{\mathrm{sat}}} (Y_1 + r \, Y_2)}} \tag{10}$$

where $\tilde{c}_0 = c_0 V$ with $V = 5$ mL and $c_0$ the initial resource concentration in the culture.

### C A simple consumer resource model for death

We model the death-phase dynamics of two bacterial species competing for a shared resource released by cellular death and necromass recycling. In the death phase, cells are carbon-starved and the dominant source of nutrients is the biomass released by dying cells. The model extends the single-species framework of Schink et al. [**?** ], and Phaiboun et al. [**?** ] to two competing species.

Let $N_1(t)$ and $N_2(t)$ denote the viable cell densities ($\mathrm{CFU\,ml^{-1}}$) of species 1 and species 2, respectively. Let $R(t)$ denote the concentration of the shared resource pool ($\mathrm{mass\,ml^{-1}}$) available to both species.

The model parameters are summarized in Table 1.

Table 1: Model parameters.

| Parameter | Description | Units |
| --- | --- | --- |
| $r_i$ | Uptake rate (resource consumption per capita) | $\mathrm{CFU^{-1} time^{-1}}$ |
| $Y_i$ | Yield: new biomass produced per unit resource consumed | $(\mathrm{CFU\ [concentration]^{-1}})$ |
| $\beta_i$ | Maintenance rate (maximum possible death rate, at $R = 0$) | $\mathrm{time^{-1}}$ |
| $c_i \equiv r_i Y_i$ | Effective resource–growth coupling constant | $(\mathrm{[concentration]^{-1}\,time^{-1}})$ |

The per-capita growth rate of species $i$ is assumed to be a linear function of the shared resource concentration $R$, since we are in the low concentration regime of the Monod curve [**?** **?** ]:

$$\gamma_i(R) = c_i R - \beta_i = r_i Y_i R - \beta_i. \tag{11}$$

This is positive when $R$ is large (net growth) and negative when $R$ is small (net death), with $\gamma_i = 0$ at the species-specific resource threshold

$$R_i^{\dagger} = \frac{\beta_i}{r_i Y_i}, \tag{12}$$

The full two-species consumer-resource system is:

$$\frac{dN_1}{dt} = N_1\big(c_1 R - \beta_1\big), \tag{13}$$

$$\frac{dN_2}{dt} = N_2\big(c_2 R - \beta_2\big), \tag{14}$$

$$\frac{dR}{dt} = -\frac{dN_1}{dt} - \frac{dN_2}{dt} - r_1 R N_1 - r_2 R N_2. \tag{15}$$

The resource dynamics in Eq. (15) reflect two processes. First, dying cells release their biomass into the resource pool (the $-dN_i/dt$ terms: when $\gamma_i < 0$, cell loss is a positive source of $R$). Second, viable cells take up resource $R$ at rate $r_i R N_i$ to meet the maintenance cost ($\beta$) required to remain viable.

Equation (15) can be rewritten compactly as

$$\frac{dR}{dt} = -\big[r_1(1 + Y_1)R - \beta_1\big]N_1 - \big[r_2(1 + Y_2)R - \beta_2\big]N_2. \tag{16}$$

In the absence of species 2 ($N_2 = 0$), the resource equation becomes

$$\frac{dR}{dt} = -\big[r_1(1 + Y_1)R - \beta_1\big]N_1. \tag{17}$$

At quasi-steady state ($dR/dt = 0$), the resource settles to

$$R_1^* = \frac{\beta_1}{r_1(1 + Y_1)}, \tag{18}$$

and the corresponding monoculture death rate is

$$\delta_1^{\text{mono}} = -\gamma_1(R_1^*) = -\left(r_1 Y_1 R_1^* - \beta_1\right) = \frac{\beta_1}{1 + Y_1}. \tag{19}$$

Thus, the monoculture death rate is entirely determined by the ratio $\beta_i/(1 + Y_i)$—set by the maintenance rate and the recycling yield— and is independent of the uptake rate $r_i$.

In coculture, a key quantity is the resource level $R_{\text{int}}$ at which the per-capita growth rates of the two species are equal, $\gamma_1(R) = \gamma_2(R)$:

$$R_{\text{int}} = \frac{\beta_1 - \beta_2}{c_1 - c_2} = \frac{\beta_1 - \beta_2}{r_1 Y_1 - r_2 Y_2}. \tag{20}$$

The sign and magnitude of $R_{\text{int}}$ relative to $R_1^*$ and $R_2^*$ determine whether the coculture dynamics diverge from or how the monoculture trajectories for the two species cross each other. The sign of the growth rate at $R_{\text{int}}$ is

$$\gamma_{\text{int}} \equiv \gamma_1(R_{\text{int}}) = c_1 R_{\text{int}} - \beta_1. \tag{21}$$

### D Relationship between monoculture maximum growth rate and death rate

A central empirical question motivating the model is whether species that grow faster in exponential phase also die faster during the death phase [**?** ]. Within the consumer-resource framework, the monoculture death rate $\delta_i^{\mathrm{mono}} = \beta_i/(1 + Y_i)$ (Eq. (19)) and the maximum per-capita growth rate

$$\gamma_i^{\max} \equiv r_i Y_i - \beta_i \tag{22}$$

since the Monod term, at high $R$, $\frac{rYR}{R+K_m} \approx rY$. Both these rates ($\gamma_{max} and \delta$) are functions of the same three parameters $(r_i, Y_i, \beta_i)$. The sign and strength of the correlation between $\gamma_i^{\max}$ and $\delta_i^{\mathrm{mono}}$ therefore depends on which parameters vary across species and which are approximately conserved.

To disentangle the contributions of each parameter, we performed a systematic sweep in which one parameter is varied continuously while the other two are held fixed. Three cases are considered, retaining only parameter combinations with $\gamma^{\max} \geq 0$ throughout, reflecting the biological constraint that a species must be capable of net growth under resource-replete conditions.

1. **Case 1 (Vary $Y$, fix $r$ and $\beta$).** With $r$ and $\beta$ fixed, $\gamma^{\max} = rY - \beta$ increases linearly with $Y$, while $\delta^{\mathrm{mono}} = \beta/(1 + Y)$ decreases monotonically. Consequently, $\gamma^{\max}$ and $\delta^{\mathrm{mono}}$ are *negatively* correlated across yield variation: species with higher yield grow faster and die slower. This reflects the purely geometric effect of $Y$ on the $\gamma$–$R$ slope without changing the maintenance rate $\beta$ (Fig. S5A).

2. **Case 2 (Vary $\beta$, fix $r$ and $Y$).** With $r$ and $Y$ fixed, increasing $\beta$ simultaneously decreases $\gamma^{\max} = rY - \beta$ and increases $\delta^{\mathrm{mono}} = \beta/(1 + Y)$. This produces a strong *negative* correlation between the two quantities, entirely mediated by the maintenance rate: species with higher maintenance requirements both grow slower and die faster in monoculture (Fig. S5B).

3. **Case 3 (Vary $r$, fix $\beta$ and $Y$).** With $\beta$ and $Y$ fixed, $\delta^{\mathrm{mono}} = \beta/(1 + Y)$ is constant regardless of $r$, while $\gamma^{\max} = rY - \beta$ increases linearly with $r$. This produces a perfectly flat (zero) correlation with $\delta^{\mathrm{mono}}$: the uptake rate controls how fast a species grows but has no bearing on how fast it dies in monoculture (Fig. S5C).

The three cases demonstrate that the sign of the growth–death correlation is not a fixed property of the model, but depends on which axis of biological variation is dominant across the species being compared. Yield variation and maintenance-rate variation both produce negative correlations in different ways, while variation in uptake rate produces no correlation at all.

For each case, the Pearson $r$ correlation between $\gamma^{\max}$ and $\delta^{\mathrm{mono}}$ are computed alongside an ordinary-least-squares regression line.

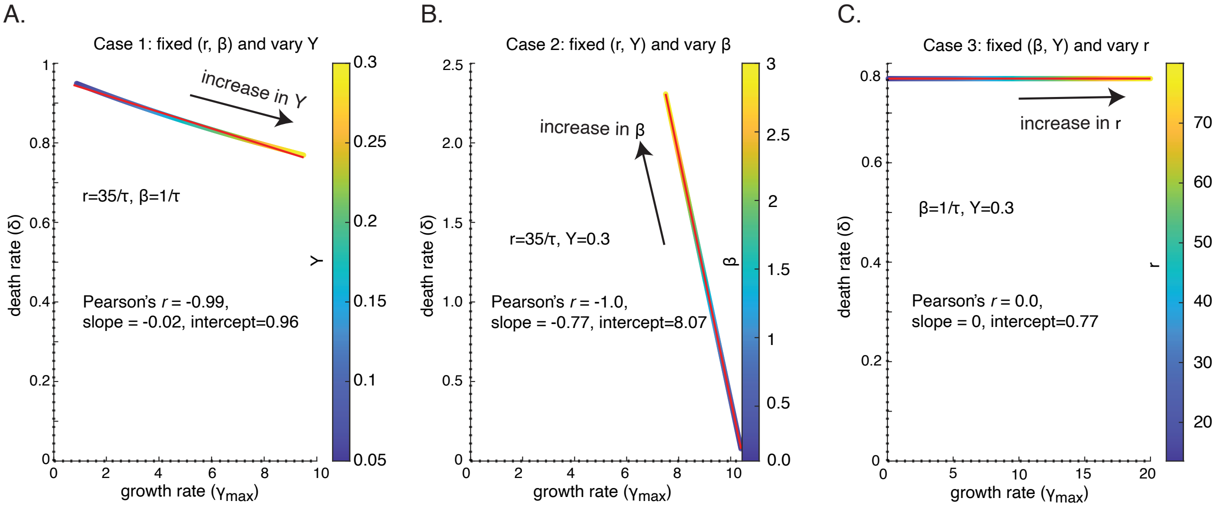


Figure S5: The growth rate ($\gamma_{max}$) and death rate ($\delta_{mono}$) in monoculture are never positively correlated within the model. Since the growth and death rates are determined by two or more of the parameters r, $\beta$, and Y, we do a systematic pairwise parameter sweep–we fix one of the parameters and vary the other two to observe what correlations exist between the monoculture death rate ($\delta = \frac{\beta}{1+Y}$) and maximum growth rate ($\gamma_{max} = rY - \beta$). Across the three possible cases, we find that in such a sweep, there is never a positive correlation between the two rates.

To assess the expected correlation when all three parameters vary simultaneously, we sampled $N = 5{,}000$ random species by drawing three biophysical parameters independently and uniformly from the joint prior

$$Y \sim \mathcal{U}(0.05,\, 0.30), \quad \beta \sim \mathcal{U}(0.2,\, 1.5)\ \text{day}^{-1}, \quad r \sim \mathcal{U}(10,\, 200)\ \text{day}^{-1}, \tag{23}$$

retaining only samples satisfying $\gamma^{\text{max}} = rY - \beta \geq 0$ (rejection sampling). These ranges were chosen to span and exceed the empirical values measured for our panel of bacterial species, which exhibit $\gamma^{\text{max}} \in [9.8,\, 18.9]\ \text{day}^{-1}$ and $\delta^{\text{mono}} \in [0.31,\, 0.75]\ \text{day}^{-1}$ , while also including slower-growing and faster-dying species not present in our panel. For each accepted sample, $\gamma^{\text{max}} = rY - \beta$ and $\delta^{\text{mono}} = \beta/(1 + Y)$ are computed, and the Pearson correlation between the two quantities are reported. Colormap encoding by $Y$ allows the contribution of yield variation to be visually distinguished within the joint scatter. Real species data are overlaid as filled black markers: empirical maximum growth rates (converted from per-hour to per-day) and monoculture stationary-phase death rates for eight bacterial species Fig. S6.

When all three parameters vary simultaneously under the broad prior of Eq. (23), the uptake rate $r$ dominates the variance in $\gamma^{\text{max}}$ through the $rY$ term. Since $r$ does not enter $\delta^{\text{mono}} = \beta/(1 + Y)$ at all, its dominance attenuates the overall Pearson correlation toward zero. The residual correlation is driven by the shared dependence on $\beta$ and $Y$, both of which contribute negatively (Cases 1 and 2 above). The real species data, overlaid on the simulated cloud, allow

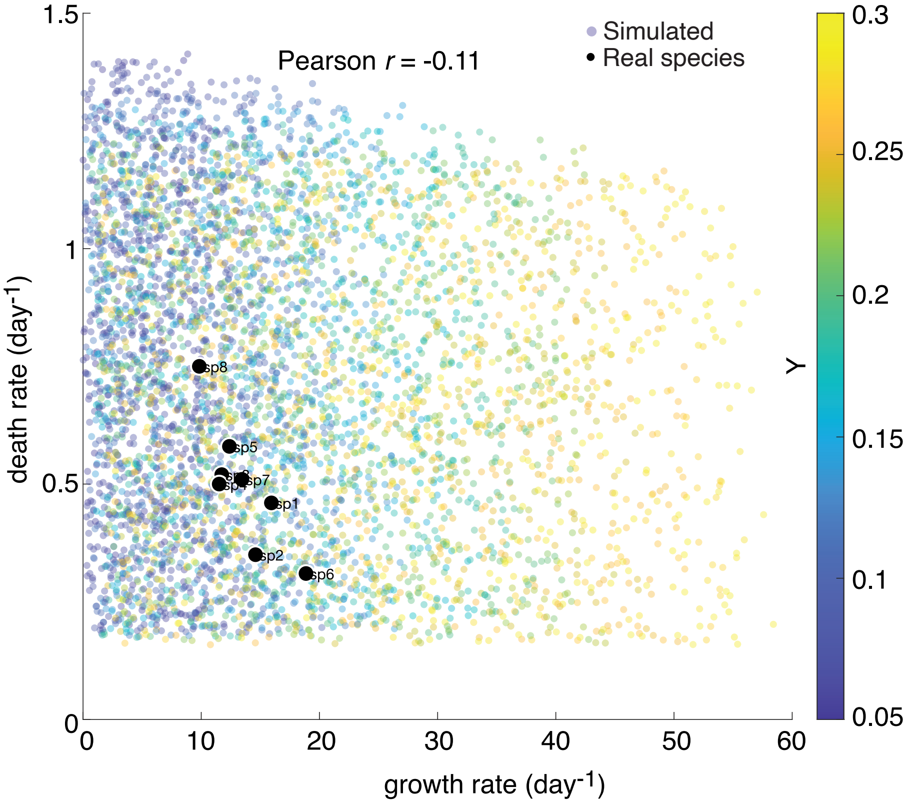


Figure S6: A joint random sampling of all three parameters also indicates that the growth rate ($\gamma_{max}$) and death rate ($\delta_{mono}$) in monoculture are never positively correlated within the model. Here we randomly sample $r$, $Y$, and $\beta$ from a uniform distribution to simulate growth and death rates for synthetic species and find that, in such a sweep, there is never a positive correlation between the two rates.

direct assessment of whether the empirically observed growth–death relationship falls within the range expected under biologically plausible parameters.

### E Numerical simulations

To improve numerical stability across the wide dynamic range of cell densities, we introduce normalized cell densities $\tilde{N}_i = N_i/N_i^{(0)}$, where $N_i^{(0)}$ is the initial cell density of species $i$. The resource $R$ is not normalized. The ODEs (13)–(15) become

$$\frac{d\tilde{N}_1}{dt} = \tilde{N}_1\big(c_1 R - \beta_1\big), \tag{24}$$

$$\frac{d\tilde{N}_2}{dt} = \tilde{N}_2\big(c_2 R - \beta_2\big), \tag{25}$$

$$\frac{dR}{dt} = -N_1^{(0)}\frac{d\tilde{N}_1}{dt} - N_2^{(0)}\frac{d\tilde{N}_2}{dt} - r_1 R\, N_1^{(0)}\tilde{N}_1 - r_2 R\, N_2^{(0)}\tilde{N}_2. \tag{26}$$

The physical cell densities are recovered as $N_i(t) = N_i^{(0)}\,\tilde{N}_i(t)$.

Numerical integration is performed using the stiff solver `ode23tb` in MATLAB, with relative tolerance $10^{-9}$ and absolute tolerance $10^{-12}$. Integration is initiated from

$$\tilde{N}_1(0) = 1, \quad \tilde{N}_2(0) = 1, \quad R(0) = R_0, \tag{27}$$

where $R_0$ is specified as a multiple of a characteristic timescale $\tau$ such that the system begins with a resource level well above both $R_1^*$ and $R_2^*$ to reflect natural depletion of resource R.

Integration is terminated by an event function that halts the solver when either $\tilde{N}_1$ or $\tilde{N}_2$ falls below $10^{-12}$, signaling effective extinction.

Unless otherwise stated, simulations use the parameter values listed in Table 2.

Table 2: Default simulation parameters.

| Parameter | Symbol | Value | Notes |
| --- | --- | --- | --- |
| Initial cell density (both species) | $N_i^{(0)}$ | $10^9$ cells $\text{ml}^{-1}$ | |
| Yield (both species) | $Y_1, Y_2$ | $0.2$ | Equal yields |
| Uptake rate, species 1 | $r_1$ | $\tau^{-1}$ | |
| Uptake rate, species 2 | $r_2$ | $1.5\,\tau^{-1}$ | |
| Maintenance rate, species 1 | $\beta_1$ | $1.5$ | |
| Maintenance rate, species 2 | $\beta_2$ | $1.0$ | |
| Initial resource | $R_0$ | $2.5\,\tau$ | |
| Characteristic timescale | $\tau$ | $10^8$ | |

### F Growth rate vs. resource concentration: motivation for the phase diagram

Equation (11) defines a family of lines in the $(\gamma, R)$ plane parameterized by $(r_i, Y_i, \beta_i)$. For species $i$, the line has slope $c_i = r_i Y_i$, is zero at $R = \beta_i/c_i$, and reaches its monoculture steady-state value $-\delta_i^{\text{mono}}$ at $R = R_i^*$.

Three geometric features of the $\gamma$–$R$ diagram encode the competitive outcome in coculture (Fig. S7):

1. **Sign of $R_{\text{int}}$.** If the two lines cross at $R_{\text{int}} > 0$, a resource concentration exists at which both species experience the same per-capita rates. If $R_{\text{int}} < 0$, the crossing is unphysical and one species always has a higher (less negative) growth rate across all relevant resource concentrations.

2. **Ordering of $R_1^*$, $R_2^*$, and $R_{\text{int}}$.** The monoculture fixed points $R_i^*$ are the resource values at which the resource equation achieves steady state in isolation. If both $R_i^*$ lie on the same side of $R_{\text{int}}$, both species experience the same sign of $\gamma_{\text{int}}$ during the transient through the intersection.

3. **Sign of $\gamma_{\text{int}}$.** A negative $\gamma_{\text{int}}$ means both species are net-dying at the intersection resource level, so the intersection occurs in the death-phase portion of the $\gamma$–$R$ diagram. A positive $\gamma_{\text{int}}$ implies both are net-growing at the crossing, which is characteristic of early coculture dynamics when resources are still abundant.

These three binary attributes—sign of $R_{\text{int}}$, ordering of the fixed points, and sign of $\gamma_{\text{int}}$—generate a discrete set of qualitatively distinct dynamical regimes that motivate the parameter-space classification described in Section G.

We classify coculture outcomes according to the *relative* death rates of the two species in monoculture vs. coculture, using the following notation (See Fig. S7 for specific example of each of the following outcomes):

- **SpF** (Slow parasitizing on Fast): the species with the faster monoculture death rate also goes extinct first in coculture.

- **M** (Mutualism): the species with the faster monoculture death rate is rescued by co-culture and both species die slower in co-culture than their respective monocultures.

- **E** (Equal Death): The intersection of the curves is the only stable fixed point, and as a result, both species die at the same rate in co-culture, where one species dies faster and the other species dies slower than their respective monoculture death rates.

- **FpS** (Fast parasitizing on Slow): the species with the slower monoculture death rate is harmed by coculture and goes extinct *before* the other because of a higher $R^*$ despite a slower death rate. This is the parasitism of the slow dier by the fast dier.

- **B** (Bistable): Like typical cases of bistability, the starting resource concentration determines which steady state the system settles to (Fig. S8),

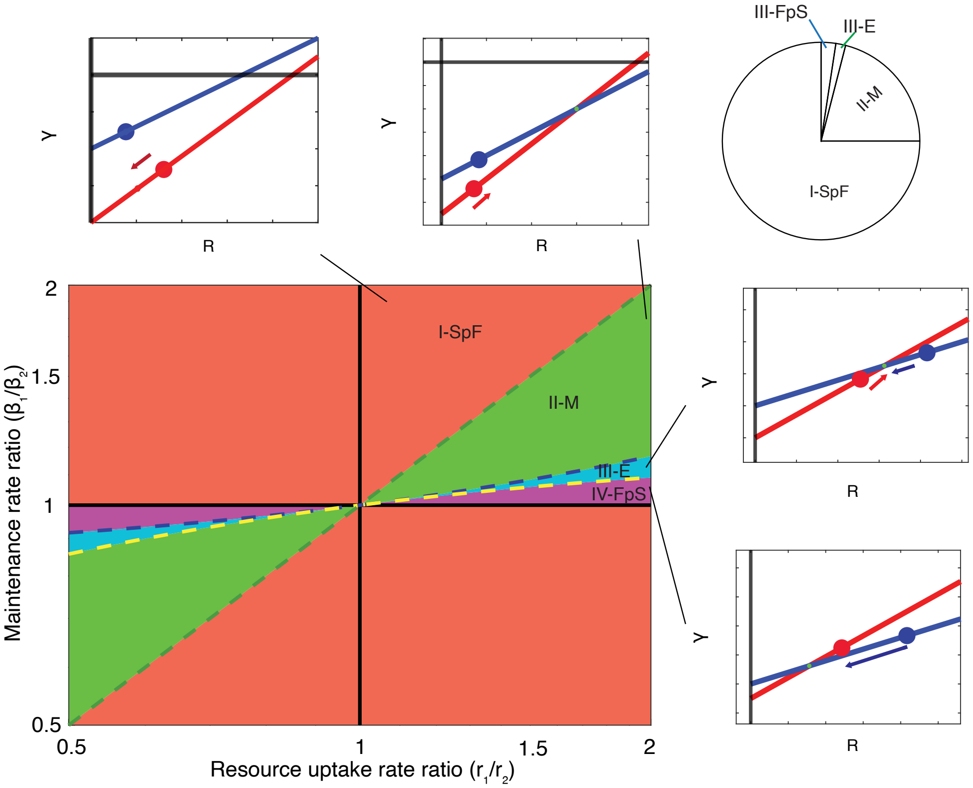


Figure S7: Phase diagrams in the $(r_1/r_2,\ \beta_1/\beta_2)$ plane computed for a $Y_1 = Y_2 = 0.2$. Each panel shows the underlying death profile configurations that result in SpF (red), M (green), FpS (magenta), bistable (dark blue), and E (cyan) outcomes Section G.

### G Parameter space classification and phase diagram

Since $Y_1 = Y_2 = Y$ (fixed, equal yields), the model dynamics depend on parameters only through two dimensionless ratios:

$$x \equiv \frac{r_1}{r_2}, \qquad y \equiv \frac{\beta_1}{\beta_2}. \tag{28}$$

The full $(r_1/r_2,\ \beta_1/\beta_2)$ plane is therefore the natural parameter space. The phase diagram is computed over the grid

$$x \in [0.5,\ 2], \quad y \in [0.5,\ 2], \tag{29}$$

Six analytically derived boundary curves partition the $(x, y)$ plane (Fig. S7). Throughout, $x = r_1/r_2$, $y = \beta_1/\beta_2$, and $Y_1 = Y_2 = 0.2$.

1. $y = 1$: the two species share equal maintenance rates ($\beta_1 = \beta_2$) and therefore identical maximum possible death rates in the limit $R \to 0$.

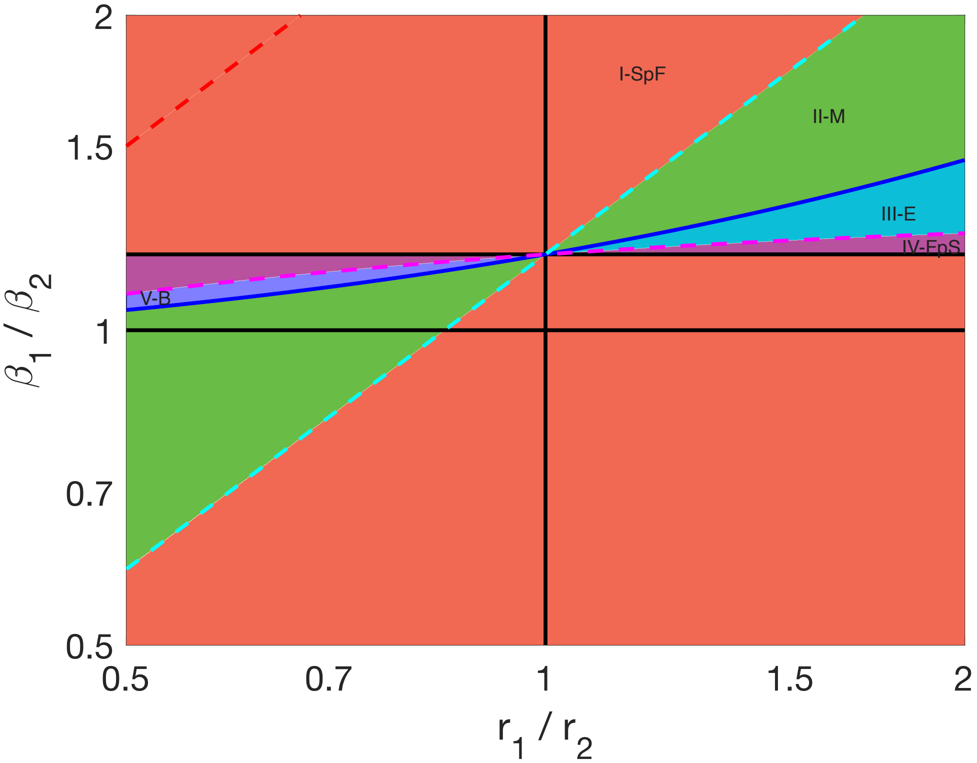


Figure S8: Phase diagrams in the $(r_1/r_2, \beta_1/\beta_2)$ plane computed for $(Y_1 = 0.3, Y_2 = 0.1)$. The panel shows the full classification into SpF (red), M (green), FpS (magenta), bistable (dark blue), and E (cyan) regions using the boundary curves derived in Section G. Unequal yields shift the boundary positions, breaking the log-log symmetry of the equal-yield case and expanding or contracting individual outcome regions.

2. $x = 1$: the two species share equal resource uptake rates ($r_1 = r_2$).

3. $y = x \dfrac{Y_1}{Y_2}$: along this curve the $\gamma$–$R$ lines intersect so that $\gamma_{\text{int}} = 0$. In the equal-yield case, this condition is equivalent to equal monoculture death rates ($\delta_1^{\text{mono}} = \delta_2^{\text{mono}}$), and the boundary collapses onto boundary 6. In the equal yields case, this boundary marks the transition between the SpF (Slow parasitizing Fast) and the M (Mutualism) outcomes.

4. $y = \dfrac{1 + xY_1}{1 + Y_2}$: the monoculture fixed point of species 1 (slower-dying species for $y > 1$) coincides with the intersection resource level ($R_1^* = R_{\text{int}}$). This curve marks the transition between the M (mutualism) and E (equal death) outcomes.

5. $y = \dfrac{1 + Y_1}{1 + Y_2/x}$: the monoculture fixed point of species 2 (faster-dying species for $y > 1$) coincides with the intersection resource level ($R_2^* = R_{\text{int}}$). Below this curve in the

upper half-plane ($y > 1$) lies the FpS (Fast parasitizing Slow) regime: the slower-dying species is harmed by co-culture and driven to extinction prematurely, while the faster-dying species benefits.

6. $y = x\,\dfrac{1 + Y_1}{1 + Y_2}$: the two species share equal monoculture steady-state resource concentrations ($R_1^* = R_2^*$). Together with boundary 4, this curve typically delineates the SpF (Slow parasitizing Fast) from the M (Mutualism) region. In the equal-yield case, it collapses onto boundary 3.

The phase diagram is generated by evaluating the six boundary conditions at every point in a given range and assigning one of the SpF/M/FpS/E outcomes.

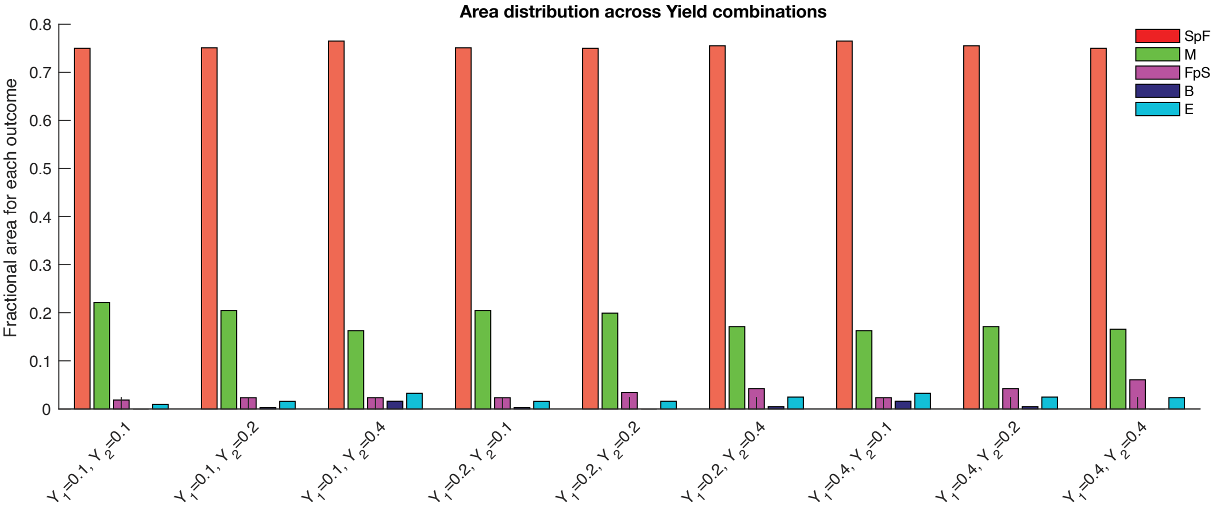


Figure S9: Fractional log-log area occupied by each competitive outcome class (SpF, M, FpS, E, and bistable) across a panel of $(Y_1, Y_2)$ combinations with $Y_i \in \{0.1, 0.2, 0.4\}$. Despite substantial variation in individual boundary positions, the SpF outcome (red) remains the dominant class across all nine combinations, and the rank ordering of outcome frequencies is mostly preserved throughout.

To assess whether the qualitative structure of the phase diagram depends on the specific yield values chosen, we repeated the classification over a $3 \times 3$ factorial grid of yield combinations with $Y_1, Y_2 \in \{0.1,\ 0.2,\ 0.4\}$, giving phase diagrams like (Figure S8). We find that the rank ordering of the five outcome classes—SpF $>$ M $>$ E $\approx$ FpS $>$ bistable —is preserved throughout the grid. This indicates that the predominance of the SpF outcome is a robust property of the model rather than an artifact of any particular yield choice as shown in Fig. S9.

### H Slow-release necromass model

The base model of Section S1 assumes that biomass is released by dying cells enters the shared resource pool instantaneously. Here we explore an alternate picture, cellular necromass is heterogeneous: a fraction is labile and rapidly consumed, while the remainder consists of recalcitrant macromolecules (cell wall components, storage polymers, tightly folded proteins) that are degraded and assimilated only slowly [**? ? ? ?** ]. To capture this distinction, we introduce an extended model in which a portion of the accumulated necromass is released into the resource pool at a slow finite rate $\varepsilon$, rather than immediately upon cell death.

Let $\Delta N_i(t) \equiv N_i(t) - N_i^{(0)}$ denote the net change in viable cell density of species $i$ relative to its initial value. Because cells are net-dying throughout the death phase, $\Delta N_i < 0$, and the quantity $-\Delta N_i \geq 0$ tracks the cumulative biomass lost from the viable population. The slow-release model appends an additional source term to Eq. (15):

$$\frac{dR}{dt} = -\frac{dN_1}{dt} - \frac{dN_2}{dt} - r_1 R N_1 - r_2 R N_2 - \varepsilon\big[\Delta N_1 + \Delta N_2\big], \tag{30}$$

where $\varepsilon \geq 0$ is a slow-release rate constant (units: $\text{time}^{-1}$). The term $-\varepsilon(\Delta N_1 + \Delta N_2)$ is non-negative whenever cells are net-dying, providing a resource input proportional to the total accumulated population loss. In the limit $\varepsilon \to 0$, Eq. (30) reduces exactly to the base model Eq. (15); for $\varepsilon > 0$, necromass is released gradually, sustaining a slower but more prolonged resource trickle than the instantaneous-recycling model predicts.

The monoculture versions of Eq. (30) are obtained by setting $N_2 \equiv 0$ or $N_1 \equiv 0$, respectively:

$$\left.\frac{dR}{dt}\right|_{\text{mono},i} = -\frac{dN_i}{dt} - r_i R N_i - \varepsilon\, \Delta N_i. \tag{31}$$

A small value of $\varepsilon$ corresponds to highly recalcitrant necromass: resources are locked in hard-to-digest cellular structures and are released on a timescale much longer than the death phase itself. A large $\varepsilon$ recovers near-instantaneous recycling. Biologically, $\varepsilon$ may reflect differences in cell-wall composition, the activity of extracellular hydrolases, or the physical environment (temperature, pH) controlling macromolecule degradation rates.

Crucially, the two species need not share the same $\varepsilon$. In the unequal-yield formulation ($Y_1 \neq Y_2$), a higher yield $Y_i$ already implies that species $i$ converts resource into biomass more efficiently; the recalcitrance of that biomass upon cell death is an independent property captured here by $\varepsilon$. The interplay between uptake efficiency, yield, and necromass recalcitrance determines whether the resource trickle from the slow-release term is sufficient to sustain the faster-dying species long enough to produce a reversal of parasitism.

In the base model with instantaneous recycling and equal yields, the competitive outcome is determined entirely by the ordering of the monoculture fixed points $R_1^*$ and $R_2^*$ relative to $R_{\text{int}}$. The slow-release term modifies the resource trajectory in coculture without altering the monoculture fixed points themselves: both $R_i^*$ and $\delta_i^{\text{mono}}$ depend only on $r_i$, $Y_i$, and $\beta_i$ (Eq. (19)), not on $\varepsilon$.

However, by prolonging the period during which the coculture resource level resides near $R_{\text{int}}$, a nonzero $\varepsilon$ can qualitatively alter the competitive outcome: a species that would otherwise go extinct first in the base model may instead be subsidized long enough by its competitor's slowly digested necromass to outlast the other species (Fig. **??**B). This is the mechanism underlying the LTSP (long-term stationary phase) switching observed experimentally, in which the apparent parasite in early coculture becomes the survivor at long timescales (Fig. **??**).

The parameter combinations for which such a reversal of parasitism is geometrically possible—independent of $\varepsilon$—are precisely those satisfying the six inequalities derived in Section I. The slow-release parameter $\varepsilon$ controls the *magnitude* of the resource subsidy; the feasible region of Section I identifies where in $(r_1/r_2,\, \beta_1/\beta_2)$ space the sign of the competitive outcome can be reversed at all.

### I Feasible region for death-phase reversal of parasitism

Within the broader phase diagram of Section G, we identify a specific sub-region of parameter space—the *feasible region*— that emerges in the unequal yields case in which the direction of parasitism reverses occurs: the species that is parasitized on in the early death phase switches roles and becomes the parasite at longer timescales. This constitutes the hallmark outcome of LTSP (long-term stationary phase) switching we observe in experiments and in the slow-nutrient-release version of our model.

The feasible region is the union of two conjugate sets, $\mathcal{F} = \mathcal{F}_{\text{orig}} \cup \mathcal{F}_{\text{symm}}$, related by the species-label exchange symmetry $(x, y) \leftrightarrow (Y_2/Y_1 \cdot 1/x,\ 1/y)$.

$\mathcal{F}_{\text{orig}}$ characterizes conditions where species 1 is the faster-dying species in monoculture but is rescued by necromass from species 2 in coculture. It is defined by the simultaneous satisfaction of six inequalities in the $(x, y) = (r_1/r_2,\, \beta_1/\beta_2)$ plane:

$$x > \frac{Y_2}{Y_1} \tag{32}$$

$$y > 1 \tag{33}$$

$$y > x\,\frac{1 + Y_1}{1 + Y_2} \tag{34}$$

$$y > \frac{1 + Y_1}{1 + Y_2} \tag{35}$$

$$y < x\,\frac{Y_1}{Y_2} \tag{36}$$

$$y > \frac{1 + Y_1}{1 + Y_2/x} \tag{37}$$

Each constraint has a precise mechanistic interpretation (Fig. **??**A):

1. **Eq.** (32)**:** $c_1 \equiv r_1 Y_1 > r_2 Y_2 \equiv c_2$. Species 1 has a steeper $\gamma$–$R$ curve, i.e., its per-capita growth rate responds more strongly to resource availability. This is the convention we adopt as a start, and later we explore the ”symmetric case” resource level.

2. **Eq.** (33)**:** $\beta_1 > \beta_2$. Species 1 has a higher maintenance rate (i.e., a higher maximum death rate at $R = 0$). Another convention we adopt for now.

3. **Eq.** (34)**:** $R_1^* > R_2^*$. The monoculture steady-state resource level of species 1 exceeds that of species 2. Derived from $\beta_1/(r_1(1 + Y_1)) > \beta_2/(r_2(1 + Y_2))$, this ensures that the two monoculture fixed points straddle each other appropriately relative to the crossing $R_{\text{int}}$.

4. **Eq.** (35)**:** $\delta_1^{\text{mono}} > \delta_2^{\text{mono}}$, i.e., $\beta_1/(1 + Y_1) > \beta_2/(1 + Y_2)$. Species 1 is the faster-dying species in monoculture. This is the defining condition for reversal of parasitism: despite dying faster alone, species 1 may be rescued in coculture.

5. **Eq.** (36)**:** $\beta_1/c_1 < \beta_2/c_2$. The resource level at which species 1’s per-capita rate crosses zero, $\gamma_1 = 0$ at $R = \beta_1/c_1$, lies *below* the corresponding threshold for species 2. This means species 1 requires less resource to transition from net death to net growth, which is the geometric condition enabling the ordering $R_1^{\gamma=0} < R_2^{\gamma=0} < R_{\text{int}}$.

6. **Eq.** (37)**:** $R_1^* < R_{\text{int}}$. The monoculture fixed point of species 1 (and species 2, refer to Eq. 34 in 3.) lies *below* the resource intersection. This means that, in the coculture trajectory, as the resource level slowly increases and passes through $R_{\text{int}}$, species 2 experiences a higher death rate than species 1—creating the window during which species 2 subsidizes species 1’s survival through slow release of nutrients.

$\mathcal{F}_{\text{symm}}$ is the species-label-swapped counterpart, where species 2 is the faster-dying species rescued by species 1. It is defined by:

$$x < \frac{Y_2}{Y_1}, \tag{38}$$

$$y < 1, \tag{39}$$

$$y < x\,\frac{1 + Y_1}{1 + Y_2}, \tag{40}$$

$$y < \frac{1 + Y_1}{1 + Y_2}, \tag{41}$$

$$y > x\,\frac{Y_1}{Y_2}, \tag{42}$$

$$y < \frac{1 + xY_1}{1 + Y_2}. \tag{43}$$

Constraints (38)–(43) are the exact analogues of (32)–(37) under species interchange. Note that constraint (43) involves $R_2^* < R_{\text{int}}$ (the role of the rescued species is now played by species 2), which yields the boundary $y = (1 + xY_1)/(1 + Y_2)$ in place of $(1 + Y_1)/(1 + Y_2/x)$.

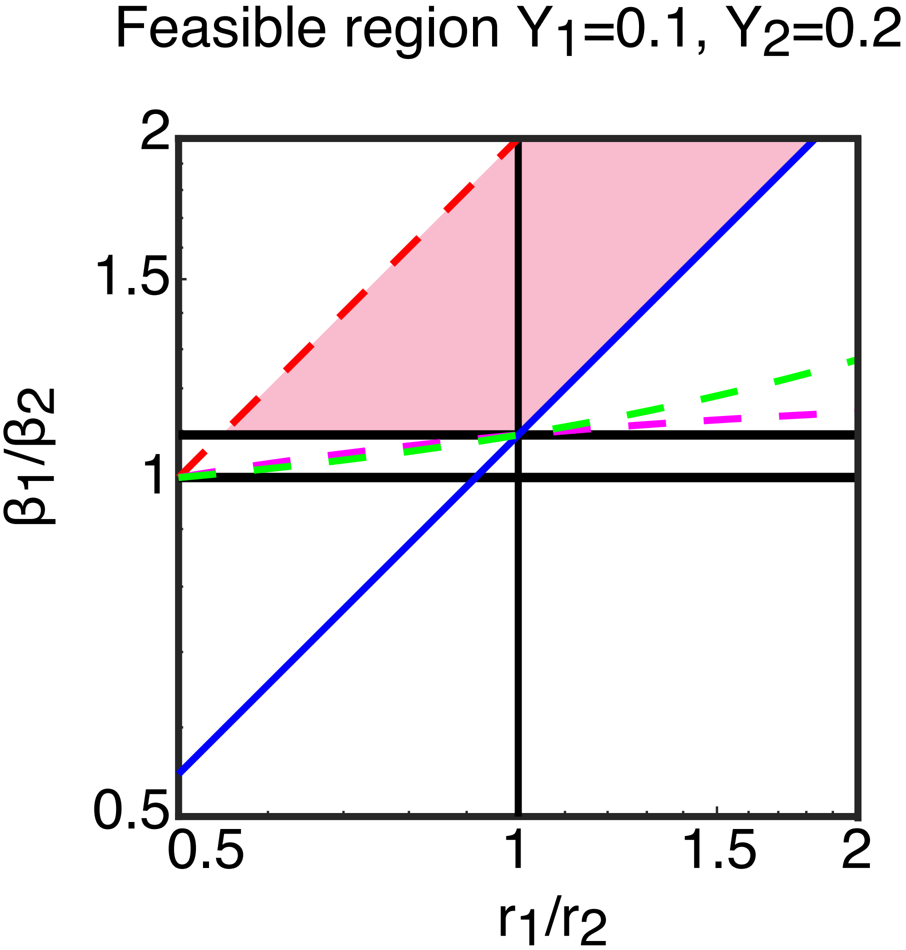


Figure S10: Feasible region $\mathcal{F} = \mathcal{F}_{\text{orig}} \cup \mathcal{F}_{\text{symm}}$ (shaded magenta) in the $(r_1/r_2,\, \beta_1/\beta_2)$ plane for $Y_1 = 0.20$, $Y_2 = 0.10$. The shaded region identifies parameter combinations for which a reversal of parasitism is possible: the species that dies faster in monoculture becomes the effective parasite in coculture due to the slow release of hard-to-digest resources. Boundary curves correspond to the six inequalities in Eqs. (32)–(37) (original region) and (38)–(43) (symmetric region). Solid blue: $y = x(1 + Y_1)/(1 + Y_2)$; red dashed: $y = xY_1/Y_2$; green dashed: $y = (1 + xY_1)/(1 + Y_2)$; magenta dashed: $y = (1 + Y_1)/(1 + Y_2/x)$; horizontal and vertical black solid lines mark $y = 1$, $y = (1 + Y_1)/(1 + Y_2)$, $x = 1$, and $x = Y_2/Y_1$.

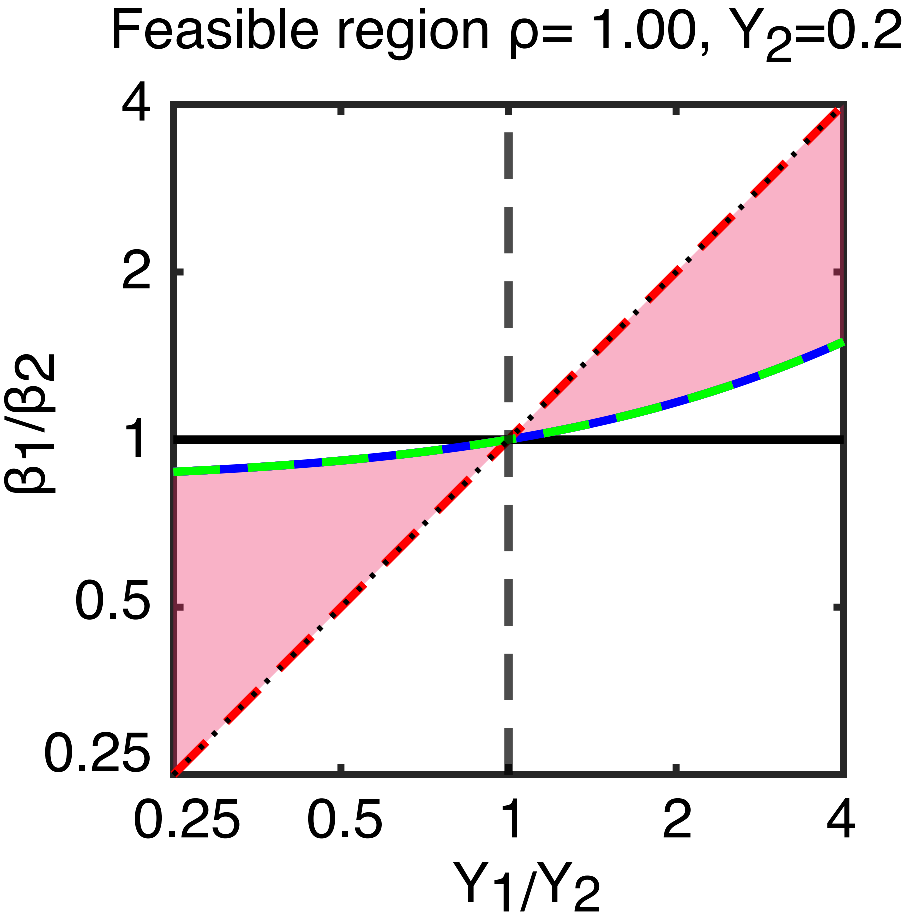


Figure S11: Phase diagram between maintenance rate ratios and yield ratios with the feasible region that allows for interactions to flip over longer timescales in light red ($\rho = \frac{r_1}{r_2} = 1.0$). A simple trade-off between maintenance ($\beta$) and resource yield ($Y$) enables switching of interactions at longer timescales.

### J Yield asymmetry and the feasible region

In the equal-yield case ($Y_1 = Y_2$), the model possesses a symmetry under simultaneous species exchange and $(x, y) \rightarrow (1/x, 1/y)$. Unequal yields break this symmetry and shift the boundaries of the feasible region as seen earlier in Fig. S8. To understand which parameter trade-offs could lead to such a reversal, we also plot the phase diagram between the maintenance rate ratios and the yield ratios, which together suggest that a trade-off between the intercept ($\beta$) and the slope ($r$ or $Y$) could lead to a role reversal (Fig. S10, Fig. S11). Furthermore, we quantify how the total fractional area of the combined feasible region $\mathcal{F}$ changes as a function of yield asymmetry $\Delta Y \equiv |Y_1 - Y_2|$, holding the parameter bounding box fixed.

Yields vary over the grid

$$Y_1,\ Y_2 \in \{0.01,\ 0.02,\ \ldots,\ 0.30\}, \tag{44}$$

giving $30 \times 30 = 900$ $(Y_1, Y_2)$ combinations. For each combination the feasible area fraction is computed via the area calculation mentioned in section G

A linear regression of $\bar{f}(\Delta Y)$ on $\Delta Y$ is fitted by ordinary least squares:

$$\bar{f}(\Delta Y) \approx a + b\,\Delta Y, \tag{45}$$

with slope $b$ and intercept $a$ reported alongside the coefficient of determination $R^2$. (Fig. S12) indicates that the fraction of feasible area increases with increasing yield asymmetry.

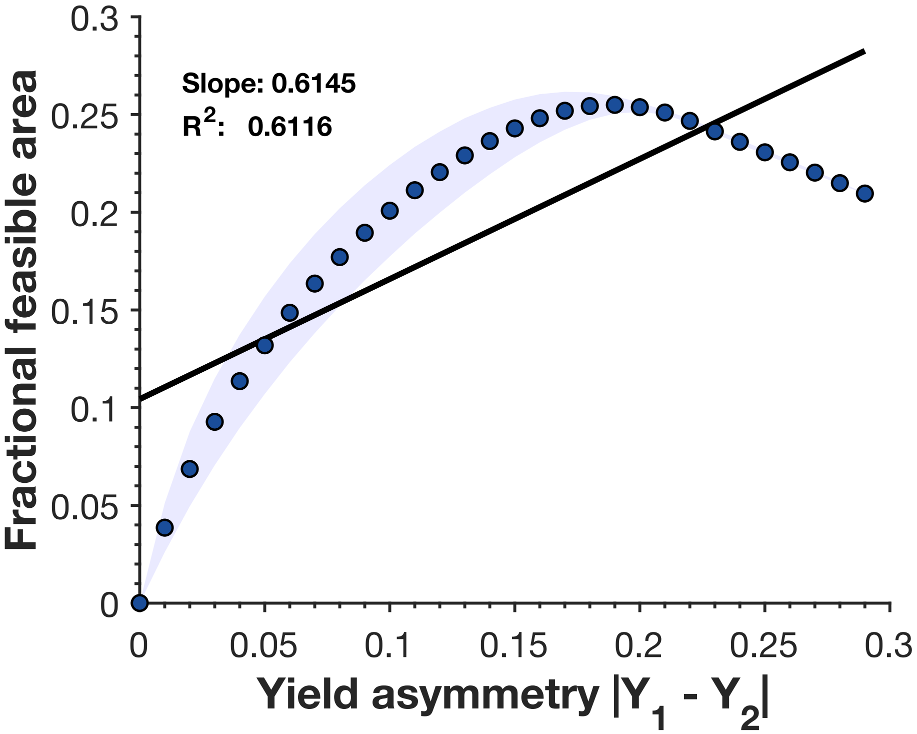


Figure S12: Fractional log-log area of the combined feasible region $\mathcal{F}$ as a function of yield asymmetry $\Delta Y = |Y_1 - Y_2|$, computed across all 900 $(Y_1, Y_2)$ combinations with $Y_i \in \{0.01, \ldots, 0.30\}$. Points show the mean area fraction within each $\Delta Y$ group; the shaded band is the 95% confidence interval ($\pm 1.96 \times \text{SEM}$). The solid line is a linear fit with slope $b = 0.615$ and $R^2 = 0.612$, indicating that greater yield asymmetry expands the feasible region for the reversal of parasitism.
